# Unified bifactorial gradients reveal conserved response programs of divergent zygnematophytes

**DOI:** 10.64898/2026.12.15.774119

**Authors:** Elisa Goldbecker, Angela de Bernardo, Tatyana Darienko, Mohammed Salem, Steffen Reiss, Thomas Pröschold, Maike Lorenz, Salim Al-Babili, Cäcilia F. Kunz, Jan de Vries

**Affiliations:** University of Göttingen, Institute for Microbiology and Genetics, Department of Applied Bioinformatics, 37077 Göttingen, Germany; University of Göttingen, Albrecht Haller Institute of Plant Sciences, Department of Experimental Phycology and Collection of Algal Cultures (SAG), 37073 Göttingen, Germany; The BioActives Lab, Plant Science Program, Biological and Environmental Science and Engineering (BESE) Division, King Abdullah University of Science and Technology (KAUST), Thuwal 23955-6900, Saudi Arabia; University of Innsbruck, Research Department for Limnology, Mondseestr. 9, 5310 Mondsee, Austria; University of Göttingen, Göttingen Center for Molecular Biosciences (GZMB), Department of Applied Bioinformatics, 37077 Göttingen, Germany; University of Göttingen, Campus Institute Data Science (CIDAS), Department of Applied Bioinformatics, 37077 Göttingen, Germany

**Keywords:** Zygnematophyceae, *Closterium*, streptophyte algae, plant terrestrialization, abiotic stress physiology, evolutionary co-expression network analysis, orthology

## Abstract

Zygnematophyceae are the closest algal relatives of land plants^1–5^ and therefore hold a pivotal position for inferring the biology of the last common ancestor of land plants and their algal sisters, and of the earliest land plants^6–8^. Here, we exposed *Closterium peracerosum–strigosum–littorale* complex NIES-68, one of the unicellular zygnematophyte models^9–14^, to 42 combinations of light intensity (25–255 µmol photons m⁻² s⁻¹) and temperature (8–36°C) and combined photophysiology, apocarotenoid profiling, and 129 transcriptomes. Temperature dominated the transcriptomic response, and high light aggravated the effects of extreme temperatures. Cell division signatures marked a broad optimum at 23–32°C, whereas cold induced *CCD1* and 3-OH-β-apo-8′-carotenal. Co-expression analysis resolved modules associated with photosynthesis, light stress, cold, and heat. We compared the *Closterium* gradient data with same obtained from *Mesotaenium*^15^ and *Spirogyra*^16^, which together span 475 million years of zygnematophyte diversification into different body plans, functions, and dynamic genome evolution^8,17–23^; we found that shared differentially regulated orthogroups mostly retained their direction of regulation, including those of *ETR1*, *FtsH*, *CAD*, and *DGAT2*. Photosynthesis and proteasome co-expression modules were conserved, whereas heat and cold programs appear lineage specific. At the levels of orthogroups and co-expression modules, we identify conserved and lineage-specific stress responses in zygnematophytes.

**HIGHLIGHTS:**

- *Closterium* profiled across 42 light × temperature combinations
- Temperature, more than light, shapes *Closterium*’s transcriptomic response
- Related stress-responsive orthogroups share their direction in three zygnematophytes
- Photosynthesis and proteasome co-expression modules are conserved in three algae

**eTOC BLURB:** Goldbecker et al. expose the transformable alga *Closterium* to 42 combinations of light and temperature and compare its responses with those of two other zygnematophytes. Photosynthesis and protein-degradation programs and key stress genes respond alike across □475 million years of divergence, whereas heat and cold programs differ.

## RESULTS AND DISCUSSION

### A light–temperature gradient defines the physiological limits of *Closterium*

We grew a unicellular representative of the algal sisters to land plants, *Closterium* (Figure 1A), for 72 h on a bifactorial gradient table spanning six light intensities (25–255 µmol photons m⁻² s⁻¹) and seven temperatures (8–36 °C), yielding 42 conditions in biological triplicate, alongside controls grown at 20°C and 25-30 µmol photons m⁻² s⁻¹ (STAR Methods; Figure S1). High light combined with extreme temperatures caused the strongest stress (Figures 1A–1C). At 255 µmol photons m⁻² s⁻¹, chloroplasts bleached and the maximum quantum yield of photosystem II (F_v_/F_m_) approached zero. F_v_/F_m_ declined gradually towards low temperatures, reaching values close to zero only at 8 °C combined with higher light intensities, but dropped sharply between 32 °C and 36 °C. At 36 °C and low light, cells showed bulges caused by enlarged vacuoles, whereas cold-exposed cells resembled controls except for more granulated chloroplasts (Figure 1A). F_v_/F_m_ at 23–32°C and 25–77 µmol photons m⁻² s⁻¹ did not differ significantly from controls, indicating a broad optimum shifted towards warmer temperatures (Figure 1C). To understand the molecular physiological effects we used this physiological setup as a framework to (a) perform global gene expression analyses via transcriptomics (Figure 1D-F) and (b) analyze the stress-responsive production of apocarotenoids.

**Figure 1.**
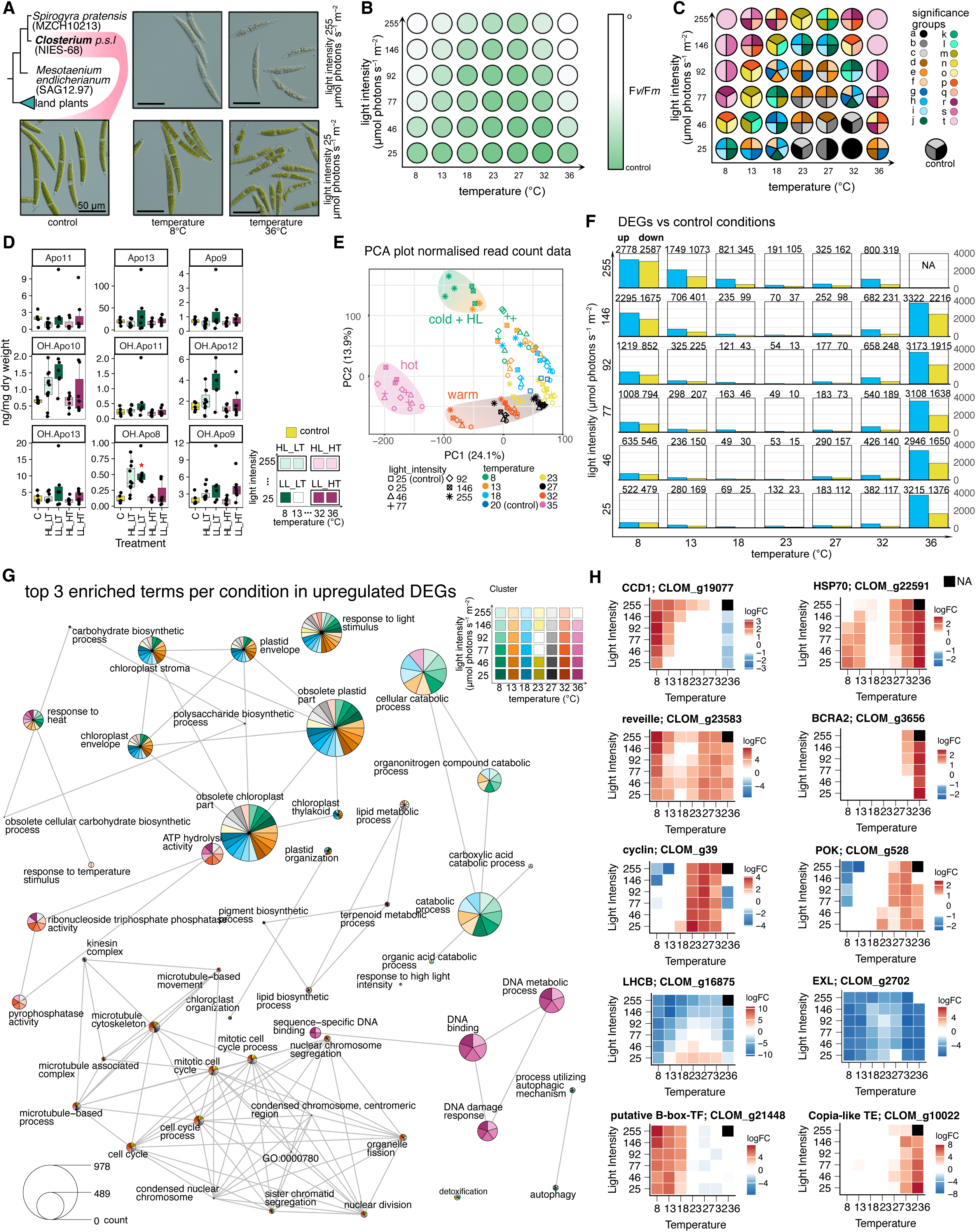
Responses of *Closterium peracerosum–strigosum–littorale* complex NIES-68 to a bifactorial gradient of light intensities and temperatures. (A) Micrographs of *Closterium* under control conditions and the four most extreme gradient conditions, taken 72–89 h after the onset of treatment. Scale bars, 50 µm. (B) Maximum quantum yield of photosystem II (F_v_/F_m_) at the point of sampling. (C) Statistical analysis of F_v_/F_m_. Data were tested for normality using a Shapiro-Wilk test and analyzed using a Kruskal-Wallis test with Bonferroni correction; groups were considered different at p < 0.001. Letters indicate significance groups. (D) Apocarotenoid levels in samples from the most extreme gradient positions and controls (n = 6 per position; positions grouped as described in STAR Methods). Data were tested for normality using a Shapiro-Wilk test, followed by a Kruskal-Wallis rank sum test and Dunn’s multiple comparisons test (Holm correction); treatments were considered significantly different from the control at p < 0.05 (asterisk). OH.Apo10, 3-OH-β-apo-10′-carotenal; OH.Apo12, 3-OH-β-apo-12′-carotenal; OH.Apo9, 3-OH-β-ionone; OH.Apo11, 3-OH-β-apo-11′-carotenone; OH.Apo13, 3-OH-β-apo-13′-carotenone; Apo9, β-ionone; Apo11, β-apo-11′-carotenone; Apo13, β-apo-13′-carotenone. HL, high light; LL, low light; HT, high temperature; LT, low temperature; C, control. (E) Principal component analysis of RNA-seq samples (qsmooth-normalized, log□-transformed counts). (F) Numbers of up- and downregulated differentially expressed genes (DEGs) per gradient condition relative to controls grown at 20°C and 20 µmol photons m⁻² s⁻¹. Genes were considered differentially expressed at a Benjamini-Hochberg-adjusted p < 0.01 and |log□ fold change| ≥ 1. NA, not analyzed (see STAR Methods). (G) GO term overrepresentation analysis of upregulated DEGs (clusterProfiler compareCluster; pvalueCutoff = 0.05, pAdjustMethod = “BH”, qvalueCutoff = 0.2). The top three enriched GO terms per condition are shown; pie charts indicate the conditions in which a term is enriched, and node size the number of genes. (H) Expression (log fold change) of selected genes across the gradient. Genes are labeled with their closest *Arabidopsis* ortholog, determined from HOGs or phylogenetic analyses (Supplemental Table; Document S1) Black squares, not analyzed. CCD1, CAROTENOID CLEAVAGE DIOXYGENASE 1; HSP70, HEAT SHOCK PROTEIN 70; BRCA2, BREAST CANCER 2-LIKE 2A; POK, PHRAGMOPLAST ORIENTING KINESIN; LHCB, LIGHT-HARVESTING CHLOROPHYLL B-BINDING; EXL, EXORDIUM-LIKE; TF, transcription factor; TE, transposable element.

Carotenoids buffer oxidative stress, and their oxidative or enzymatic cleavage by carotenoid cleavage dioxygenases (CCDs) yields apocarotenoids, which act as stress signals and as precursors of abscisic acid and strigolactones^24^. Zygnematophytes are the only organisms outside of land plants that have (co-)orthologs of the bona fide ABA receptors of the PYR/PYL family^25,26^; yet their occurrence appears limited to certain orders of zyngematophytes^19^, they act independent of ABA^27^, and the overall wiring of the cascade likely runs different^28^. It is thus an exciting question whether other apocarotenoids act as such key stress signals in zygnematophytes.

We profiled apocarotenoids at the extremes of the gradient (Figure 1D) and found that 3-OH-β-apo-8′-carotenal—that is, like 3-OH-β-cyclocitral, formed via oxidative cleavage at the 7,8 (or 7′,8′) double bond—increased significantly at low temperature and low light relative to controls. Non-significant increases in the cold were also seen for 3-OH-β-apo-8′-carotenal under high light and for 3-OH-β-apo-10′- and 3-OH-β-apo-12′-carotenal. CCD1 has the broadest substrate specificity^29^, and zygnematophytes encode orthologs of CCD1, CCD8, and the CCD10 group, which contains ZAS^30,31^ (Document S1). Consistently, a *CCD1* ortholog was upregulated in the cold (Figure 1H). Since β-Ionone and β-cyclocitral were also stress responsive in *Mesotaenium*^32^, it appears that volatile apocarotenoids represent stress markers in unicellular zygnematophytes.

### Temperature dominates the transcriptomic response

Principal component analysis separated the transcriptomes primarily by temperature, mirroring the gradient, whereas light intensity separated samples only within temperature groups (Figures 1E and Document S1). Compared with controls, we detected differentially expressed genes (DEGs) in all 41 analyzed conditions (Figure 1F); the 36°C/255 µmol photons m⁻² s⁻¹ condition was excluded because one replicate failed quality control. The fewest DEGs occurred at 23 °C and 77 µmol photons m⁻² s⁻¹, possibly because pre-cultures were grown at 60–80 µmol photons m⁻² s⁻¹. Extreme temperatures (8°C and 36°C) caused the strongest deregulation, whereas high light near control temperature (23°C, 255 µmol photons m⁻² s⁻¹) had only mild effects. High light aggravated temperature stress, but asymmetrically: at 36°C, temperature dominated the response, whereas at 8°C, DEG numbers rose steeply with light intensity.

Upregulated DEGs were enriched for chloroplast-related Gene Ontology (GO) terms from 8°C to 32°C—at both low and high light up to 18°C, but only at high light above that (Figure 1G). Catabolic processes were mainly enriched under high light and low temperature, autophagy only at the most extreme temperatures, and DNA damage response at 36°C. Cell division terms were enriched at 23–32°C, mostly at lower light, coinciding with the F_v_/F_m_ optimum. Orthologs of cyclin and PHRAGMOPLAST ORIENTING KINESIN (POK) were upregulated at 23–32°C and downregulated under cold and high light (Figure 1H), suggesting that cell division is promoted at warm temperatures and actively stalled below 13°C.

### Marker genes reveal conserved and lineage-specific responses

Several genes followed the physiological grid: as expected, an *HSP70* ortholog was strongly induced by heat and moderately by cold, *LHCB* genes were repressed under high light and at the most extreme temperatures, and a *BRCA2* ortholog was induced at ≥ 32°C, matching the DNA damage signature (Figure 1H). Land plant cold responses center on C-REPEAT BINDING FACTORs (CBFs) of the DREB family, which originated in the common ancestor of land plants and zygnematophytes and radiated independently in both lineages^33^. *Closterium* DREB orthologs (N0.HOG0000037) were, however, mainly upregulated under heat (Figure S2), suggesting that stress-dependent DREB regulation may be ancient, whereas CBF-mediated cold signaling is likely an embryophyte innovation.

Among the most responsive genes were orthologs of *EXORDIUM-LIKE* (*EXL*), which mediates cell expansion in *Arabidopsis*^34^. *EXL* is expanded in *Closterium*, possibly reflecting the extensive copy number variation in this species complex^35^, and most paralogs were repressed under high light and at low and high temperatures (Figures 1H and Document S1). The two *Closterium* orthologs of the MYB-type clock regulator *REVEILLE* (*RVE*)^36–38^ were upregulated in most conditions, most strongly under high light and cold. Putative B-box transcription factors closest to *Arabidopsis* BBX28 and BBX29 were induced by cold and repressed by heat (Figures 1H and S3). BBX28 and BBX29 modulate the circadian clock and negatively regulate cold tolerance^39,40^, BBX28 acts in HY5–COP1 light signaling^41^, and cold induction of BBX29, which directly regulates *RVE1*, is conserved across eudicots^40^. RVE is well-known as a nexus integrating light and temperature^42^. Together with the BBX28/29, our data hence captured integrators that balance light and temperature responses that were present already in the last common ancestor of land plants and zygnematophytes.

About half of the 429 *Closterium* Copia-like transposable elements (TEs) in a HOG shared only with *Zygnema cylindricum* (N0.HOG0000079) were strongly heat induced (Figure 1H; Supplemental Tables). Heat can release TE silencing in *Arabidopsis*^43^, and heat-responsive TEs also occur in *Mesotaenium*^15^, suggesting that heat activation of TEs is shared by land plants and zygnematophytes.

### Co-expression modules capture photosynthesis, stress, and cell division programs

Weighted gene co-expression network analysis (WGCNA) resolved 28 modules of 38 to 2,968 genes, plus 1,756 unassigned genes (grey) (Figure 2A). The turquoise module correlated positively with F_v_/F_m_ and negatively with light intensity, capturing programs of unstressed cells, and was enriched for chloroplast and photosynthesis terms (Figure 2B). Its hub genes (the most connected genes within a module) included *EXL*, *ACETYL-COA SYNTHETASE* (*ACS*), *PSAD*, and a thioredoxin. Several hubs lack *Arabidopsis* orthologs or belong to zygnematophyte-specific HOGs (Supplemental Tables), suggesting that even photosynthesis and redox regulation involve clade-specific regulators.

**Figure 2.**
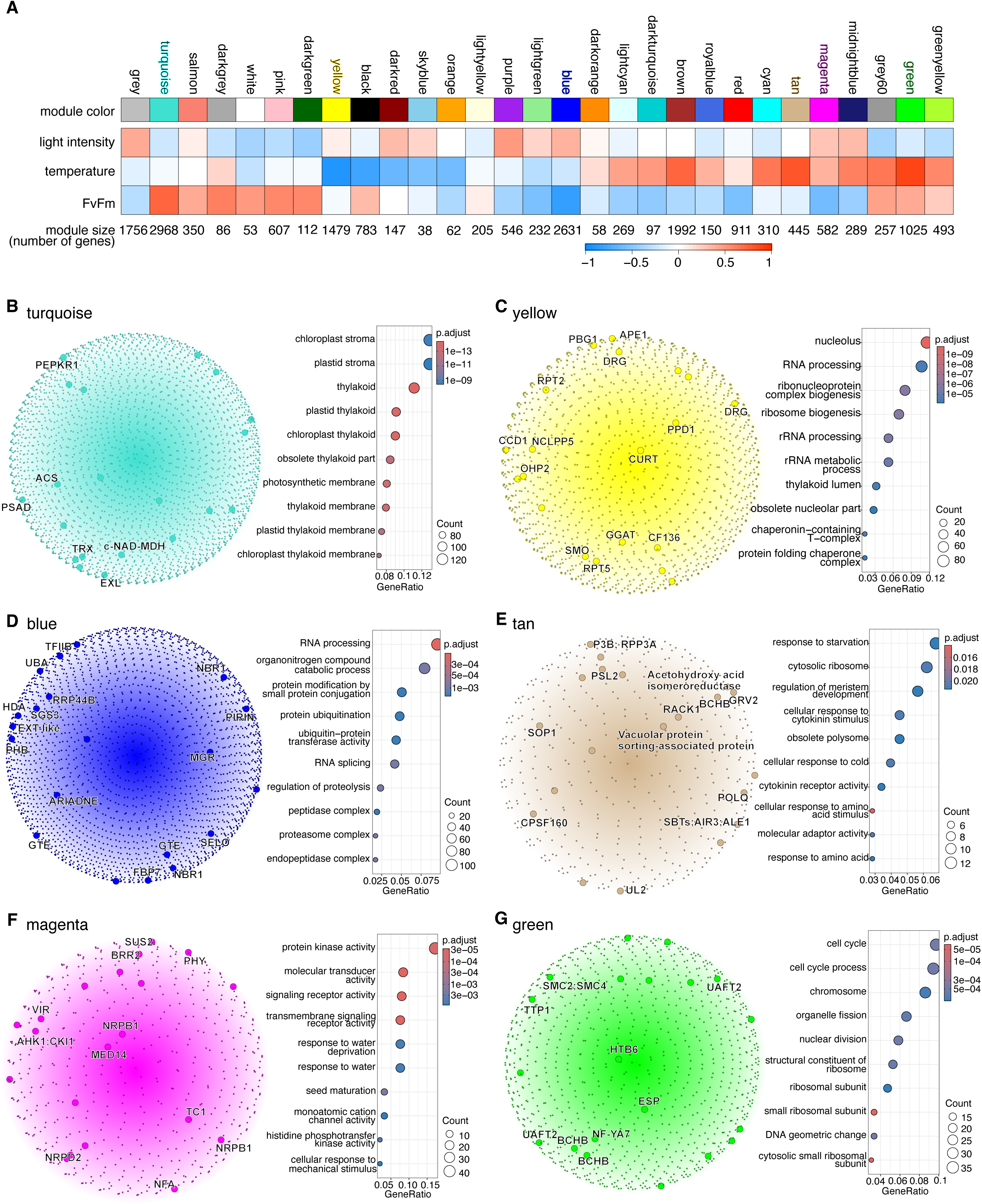
Weighted gene co-expression network analysis reveals coordinated expression programs in *Closterium*. (A) Module–trait relationships of the WGCNA modules. Colored squares represent modules; the heatmap shows the correlation coefficient (r) of each module eigengene with light intensity, temperature, and F_v_/F_m_ (red, positive; blue, negative). Significant correlations (p < 0.05) are marked with an asterisk. Module sizes (number of genes) are given below. (B–G) Modules turquoise (B), yellow (C), blue (D), tan (E), magenta (F), and green (G). Points represent genes within the module; larger points denote hub genes, the 20 most connected genes (ranked by intramodular connectivity, kWithin). Hub genes are labeled with their closest *Arabidopsis* homolog(s) based on OrthoFinder HOGs; unlabeled hubs lack *Arabidopsis* genes in their HOG. The arrangement of hub genes is a plotting artifact without biological meaning. Dot plots show GO term overrepresentation (clusterProfiler enricher; pvalueCutoff = 0.05, qvalueCutoff = 0.2). Hub gene abbreviations: turquoise: PEPKR1, PHOSPHOENOLPYRUVATE CARBOXYLASE-RELATED KINASE 1; ACS, ACETYL-COA SYNTHETASE; PSAD, PHOTOSYSTEM I SUBUNIT D-2; TRX, THIOREDOXIN; EXL, EXORDIUM-LIKE; c-NAD-MDH, CYTOSOLIC NAD-DEPENDENT MALATE DEHYDROGENASE. Blue: TFIIB, TRANSCRIPTION FACTOR IIB; UBA, UBIQUITIN-ACTIVATING ENZYME 2; RRP44B, RRP44 HOMOLOG B; HDA, HISTONE DEACETYLASE; SGS3, SUPPRESSOR OF GENE SILENCING 3; EXT-like, EXTENSIN-LIKE; GTE, GLOBAL TRANSCRIPTION FACTOR GROUP E; SELO, SELENOPROTEIN O; NBR1, NEXT TO BRCA1 GENE 1; MGR, MAGNESIUM RELEASE; FBP7, F-BOX PROTEIN 7; PHB3/4/5, PROHIBITIN 3/4/5. Yellow: APE1, ACCLIMATION OF PHOTOSYNTHESIS TO ENVIRONMENT; PBG1, 20S PROTEASOME BETA SUBUNIT G1; DRG, DEVELOPMENTALLY REGULATED G-PROTEIN; RPT2/RPT5, REGULATORY PARTICLE AAA-ATPASE 2/5; PPD1, PSBP-DOMAIN PROTEIN 1; CURT, CURVATURE THYLAKOID; NCLPP5, NUCLEAR CLPP 5; CCD1, CAROTENOID CLEAVAGE DIOXYGENASE 1; OHP2, ONE-HELIX PROTEIN 2; GGAT, GLUTAMATE:GLYOXYLATE AMINOTRANSFERASE; SMO, STEROL 4-ALPHA-METHYL-OXIDASE 2; CF136, HIGH CHLOROPHYLL FLUORESCENCE 136. Tan: P3B/RPP3A, RIBOSOMAL P3 PROTEIN A/B; PSL2, PRIORITY IN SWEET LIFE 2; GRV2, GRAVITROPISM DEFECTIVE 2; BCHB, BEACH-DOMAIN HOMOLOG B; SOP1, SUPPRESSOR OF PAS2 1; CPSF160, CLEAVAGE AND POLYADENYLATION SPECIFICITY FACTOR 160; RACK1, RECEPTOR FOR ACTIVATED C KINASE 1; POLQ, POLYMERASE THETA; SBTs/AIR3/ALE1, SUBTILISIN-LIKE SERINE ENDOPEPTIDASES/AUXIN-INDUCED IN ROOT CULTURES 3/ABNORMAL LEAF SHAPE 1; UL2, RIBOSOMAL PROTEIN UL2. Magenta: SUS2, ABNORMAL SUSPENSOR 2; PHY, PHYTOCHROME; VIR, VIRILIZER; AHK1/CKI1, HISTIDINE KINASE 1/CYTOKININ-INDEPENDENT 1; NRPB1, RNA POLYMERASE II LARGE SUBUNIT; MED14, MEDIATOR SUBUNIT 14; TC1, TRAF CANDIDATE 1; NRPD2, NUCLEAR RNA POLYMERASE D2 SUBUNIT; NAP, NUCLEOSOME ASSEMBLY PROTEIN. Green: SMC2/4, STRUCTURAL MAINTENANCE OF CHROMOSOMES 2/4; UAFT2, UDP-ARABINOFURANOSE TRANSPORTER 2; TTP1, TETRAPYRROLE BIOSYNTHESIS-REGULATING TETRATRICOPEPTIDE-REPEAT PROTEIN 1; ESP, EXTRA SPINDLE POLES; BCHB, BEACH-DOMAIN HOMOLOG B; NF-YA7, NUCLEAR FACTOR Y SUBUNIT A7.

The blue module mirrored turquoise, was enriched for RNA processing and protein degradation terms (Figure 2D), and had ubiquitination-related hubs (UBA2, ARIADNE)^44,45^, the autophagy receptor^46^ NBR1, and a PROHIBITIN ortholog (PHB3/4/5). PHB3, which links the mitochondrial respiratory chain to development^47^, was also a hub of a high-light module in *Mesotaenium*^15^. The yellow module was associated with low temperature and enriched for rRNA processing and chaperonin terms (Figure 2C). Its hubs included ONE-HELIX PROTEIN 2 (OHP2), which functions in photosystem II biogenesis and repair in *Arabidopsis* but not *Chlamydomonas reinhardtii*^48,49^, CURVATURE THYLAKOID^50^ (CURT), 26S proteasome regulatory subunits (RPT2, RPT5)^51^, and CCD1, linking cold-induced apocarotenoid production to plastid-related signaling. The heat-associated tan module was enriched for starvation, cytokinin, and amino acid response terms (Figure 2E), with hubs such as SOP1, required for nuclear RNA quality control^52^, and the signaling scaffold^53^ RACK1.

Matching the warm-temperature cell division signature, the green, grey60, and greenyellow modules positively correlated with temperature and were enriched for cell cycle terms (Figure 2G). Green hubs included the condensin subunits SMC2 and SMC4 and BEACH-domain proteins^54^, which act in vacuolar trafficking and tip growth in *Arabidopsis*^55^ and might contribute to the regrowth of semicells after division. Thus, our data capture conserved cell division programs that are titratable by warm temperatures, potentially paving the way for studies on cytokinesis in this unicellular zygnematophyte model.

The signaling-enriched magenta module (Figure 2F) had hubs including AHK1 and phytochrome homologs, RNA polymerase II and IV subunits, the Mediator subunit^56^ MED14, and mRNA processing factors^57,58^. The magenta module showed negative correlation with F_v_/F_m_ and can thus be interpreted as stress module. That histidine kinases feature strongly therein fits our current picture that zygnematophyte stress responses rest on kinase tracks^32,59,60^— such as homologs of AHK1, a known osmostress nexus^61^. We thus next turned to comparing the responses of *Closterium* with those of *Mesotaenium* and *Spirogyra* exposed to the bifactorial gradient^15,16^.

### Shared responses across three zygnematophytes bear out on the bifactorial grid

*Closterium* (Desmidiales), *Mesotaenium* (Serritaeniales), and *Spirogyra* (Spirogyrales) differ in body plan and habitat (Figure 3A). Because pre-experiments showed that *Closterium* tolerated less light, its gradient was shifted to lower light intensities and higher temperatures than that used for *Mesotaenium* and *Spirogyra*^15,16^. We therefore grouped conditions into 3 × 3 light–temperature bins of two to six samples per species (Figure 3B). In all three species, average F_v_/F_m_ was highest in the low-light/mid-temperature bin and close to zero in the high-light/low-temperature bin (Figure 3C), showing that each set-up reached the species’ tolerance limits; all three were more strongly affected by cold than by heat. *Mesotaenium* showed the strongest transcriptomic response, closely followed by *Closterium*, whereas *Spirogyra* responded weakest, even considering its smaller genome (Figure 3D). This may reflect the ecology of *Spirogyra*, which typically forms rapid mass developments in shallow, often temporary water bodies with strongly fluctuating conditions; such habitats may favor constitutively expressed protective programs over strong transcriptional induction, as proposed for example, for stress-tolerant corals^62^. *Mesotaenium* and *Spirogyra* responded most strongly to high light and heat, *Closterium* to high light and cold; the weaker *Closterium* response to high light and heat likely reflects binning, as this bin contains only three *Closterium* conditions and lacks the 36°C/255 µmol photons m⁻² s⁻¹ condition (Figure 1F).

**Figure 3.**
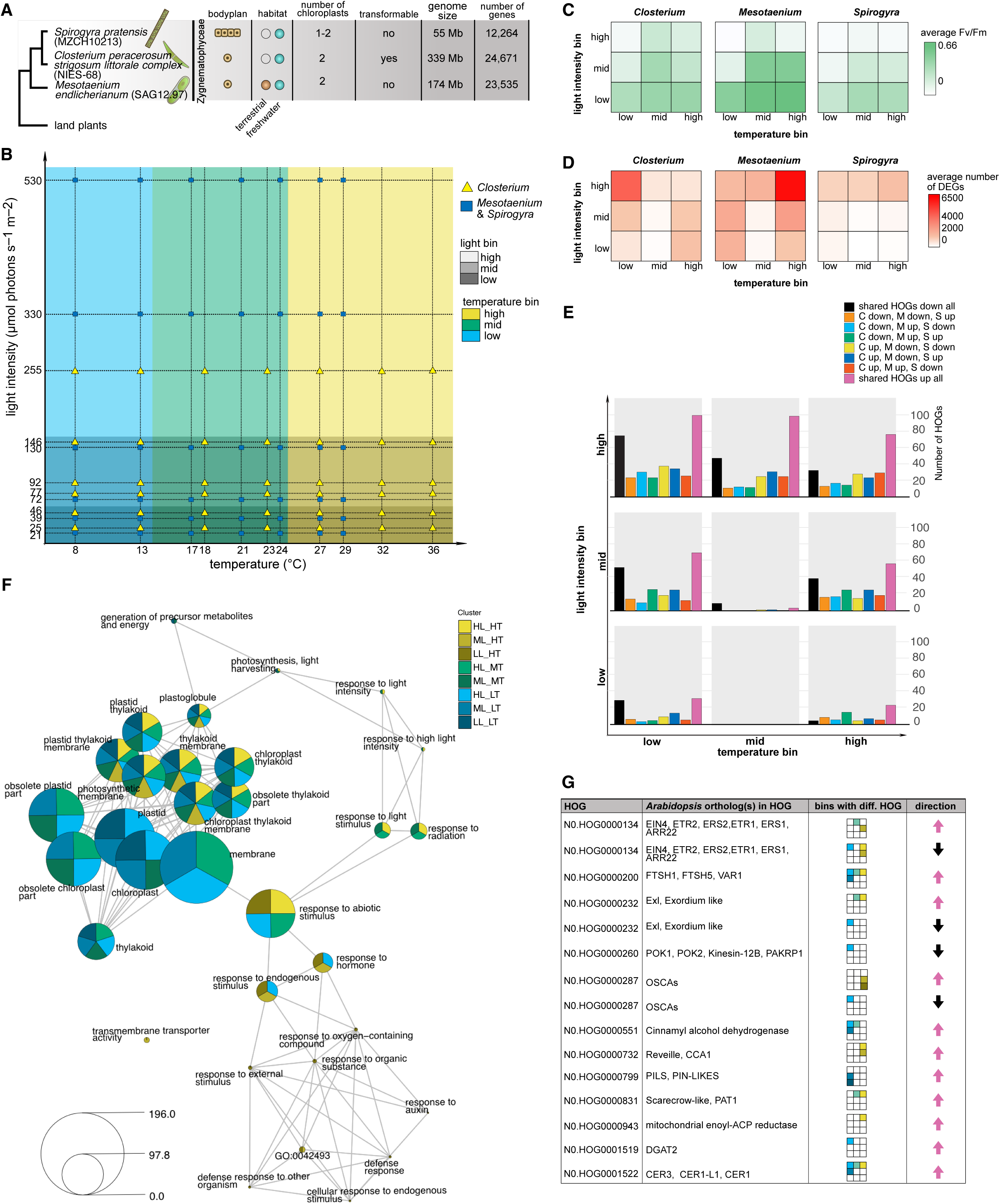
Conserved gene expression responses across three Zygnematophyceae. (A) Phylogenetic relationships of *Spirogyra pratensis* MZCH10213, *Closterium peracerosum–strigosum–littorale* complex NIES-68, and *Mesotaenium endlicherianum* SAG 12.97, with body plan, habitat, number of chloroplasts, transformability, and genome statistics. (B) Experimental conditions of the gradient experiments. *Spirogyra* and *Mesotaenium* were treated under identical conditions, whereas *Closterium* received lower light intensities and higher temperatures. For comparison, conditions were grouped into nine bins (three light intensity × three temperature bins). *Mesotaenium* and *Spirogyra* data are from Dadras et al.^15^ and Goldbecker et al.^16^. (C) Average F_v_/F_m_ per light × temperature bin. (D) Average number of DEGs per bin; DEGs were recalculated for all three species using the same workflow (STAR Methods). (E) HOGs differentially expressed within the same bin in all three species, split by direction of regulation per species (C, *Closterium*; M, *Mesotaenium*; S, *Spirogyra*). Because HOGs can contain several gene copies, a HOG can be counted as both up- and downregulated within a bin. (F) GO term overrepresentation analysis of shared differentially regulated HOGs. GO terms were assigned to a HOG only if shared by all three species (clusterProfiler compareCluster; pvalueCutoff = 0.05, pAdjustMethod = “BH”, qvalueCutoff = 0.2). The top ten enriched GO terms per bin are shown. HL/ML/LL, high/mid/low light; HT/MT/LT, high/mid/low temperature. (G) Selected HOGs that are up- or downregulated in all three species, labeled with the closest *Arabidopsis* homolog(s) in the HOG. Colored squares indicate the bins in which the HOG is differentially regulated; arrows show the direction of regulation.

Using hierarchical orthogroups (HOGs), we identified HOGs differentially regulated within the same bin in all three species (Figure 3E). They were most numerous under high light, and HOGs regulated in the same direction in all three species clearly outnumbered those with discordant regulation. Shared HOGs were enriched for plastid and photosynthesis terms in almost all bins, and in the low-light/high-temperature bin also for abiotic stimulus, hormone, and defense responses (Figure 3F).

Among the concordantly regulated HOGs (Figure 3G), the HOG containing the ethylene receptor^63^ ETR1 was upregulated under high light/mid temperature and mid light/high temperature but downregulated under heat and under combined cold and high light. In *Spirogyra*, the responding gene is the functional ETR1 ortholog^64^, whereas in *Closterium* and *Mesotaenium*, members of a closely related ETR1-like clade respond (Figure S4), supporting a conserved role of ethylene receptors in stress signaling^32^. The *EXL* HOG switched from repression under high light and cold to induction at mid to high temperatures; together with its responses to UV and osmotic stress^59,60,65^, this suggests that EXL integrates diverse stresses in zygnematophytes. The HOG containing the chloroplast proteases FtsH1 and FtsH5, which are required for D1 turnover during photosystem II repair^66^, was induced under all high-light conditions, whereas orthologs of the protease-inactive FtsHi^67^ did not respond, suggesting that fine-tuned FtsH-based repair predates the split of zygnematophytes and land plants — also roughly mirroring the pattern observed in plastid genomes^68^.

*CINNAMYL ALCOHOL DEHYDROGENASE* (*CAD*) homologous to those enzymes of the phenylpropanoid pathway^69^, which produces photoprotective phenolics^70^, was induced under high light at low to mid temperatures in all three species. This warrants attention, despite the fact that the routing to phenolics likely does not operate via the bona fide phenylpropanoid pathway in zygnematophytes^59,71–73^ raising their role as hubs in UV responsiveness in *Mesotaenium*^59,60^ to the level as general stress hubs. The fatty acid metabolism genes *ECERIFERUM1/3* (*CER1/3*) and *DGAT2* were likewise upregulated under high light. CER proteins produce cuticular waxes in land plants^74^, which zygnematophytes are not known to have, and DGAT2 synthesizes triacylglycerol, which accumulates in lipid droplets that have frequently been observed in stressed *Mesotaenium*^15,75^. Scarecrow-like GRAS transcription factors, a synapomorphy of zygnematophytes and land plants^76^, also contributed to the shared high-light response (Figure 3G). Finally, the HOG of POKs, which position the phragmoplast at the division plane^77^, was downregulated under high light and cold in all three species. *Spirogyra* divides by a combination of a (possibly divergent) phragmoplast and furrowing^78,79^, and its POKs co-express with cell division genes^16^, whereas *Closterium* divides by an ingrowing septum without a reported phragmoplast^80,81^. As in *Physcomitrium patens* caulonemal cells, where POK homologs mark the division plane without a phragmoplast^82^, POKs may act in *Closterium* division independently of one.

### Conserved and divergent co-expression programs of zygnematophytes

To understand the evolution of biological programs gleaned from the zygnematophyte transcriptomes, we compared the WGCNA modules of the three species^15,16^ by the Jaccard similarity of their HOG content (threshold 0.06; Figure 4A). Six *Closterium* modules resembled six *Mesotaenium* modules, and five resembled four *Spirogyra* modules. *Closterium* turquoise, *Mesotaenium* blue, and *Spirogyra* blue were similar in HOG composition, correlated negatively with light intensity and temperature and positively with F_v_/F_m_, and were enriched for chloroplast and thylakoid terms (Figure 4B), indicating a conserved photosynthesis program of unstressed cells. *Mesotaenium* black resembled *Closterium* blue and *Spirogyra* green and turquoise, all correlated with light intensity and negatively with F_v_/F_m_, and shared RNA metabolism enrichment with both *Spirogyra* modules. It also resembled *Closterium* yellow, which instead correlated with low temperature, suggesting that the same program is activated by high light in *Mesotaenium* and *Spirogyra* but by cold in *Closterium*. *Mesotaenium* yellow, similar to *Closterium* blue and *Spirogyra* green and turquoise, was activated under high light and low temperature, and these modules are associated with proteasome function (Figure 2D)^16^, pointing to a conserved induction of protein degradation under severe stress. By contrast, *Mesotaenium* turquoise and *Spirogyra* yellow, which correlated with light intensity and temperature and are associated with catabolism and lipid metabolism^15^, had no counterpart in *Closterium*, where lipid metabolism genes formed the royalblue module with different trait correlations (Figure S1). *Closterium* skyblue and *Mesotaenium* darkorange were strikingly similar but overlapped little with *Spirogyra* modules; both contain mitochondrial respiratory chain genes (Document S1), suggesting that parts of the mitochondrial genome are contained in the *Closterium* and *Mesotaenium* nuclear assemblies but not in that of *Spirogyra*.

**Figure 4.**
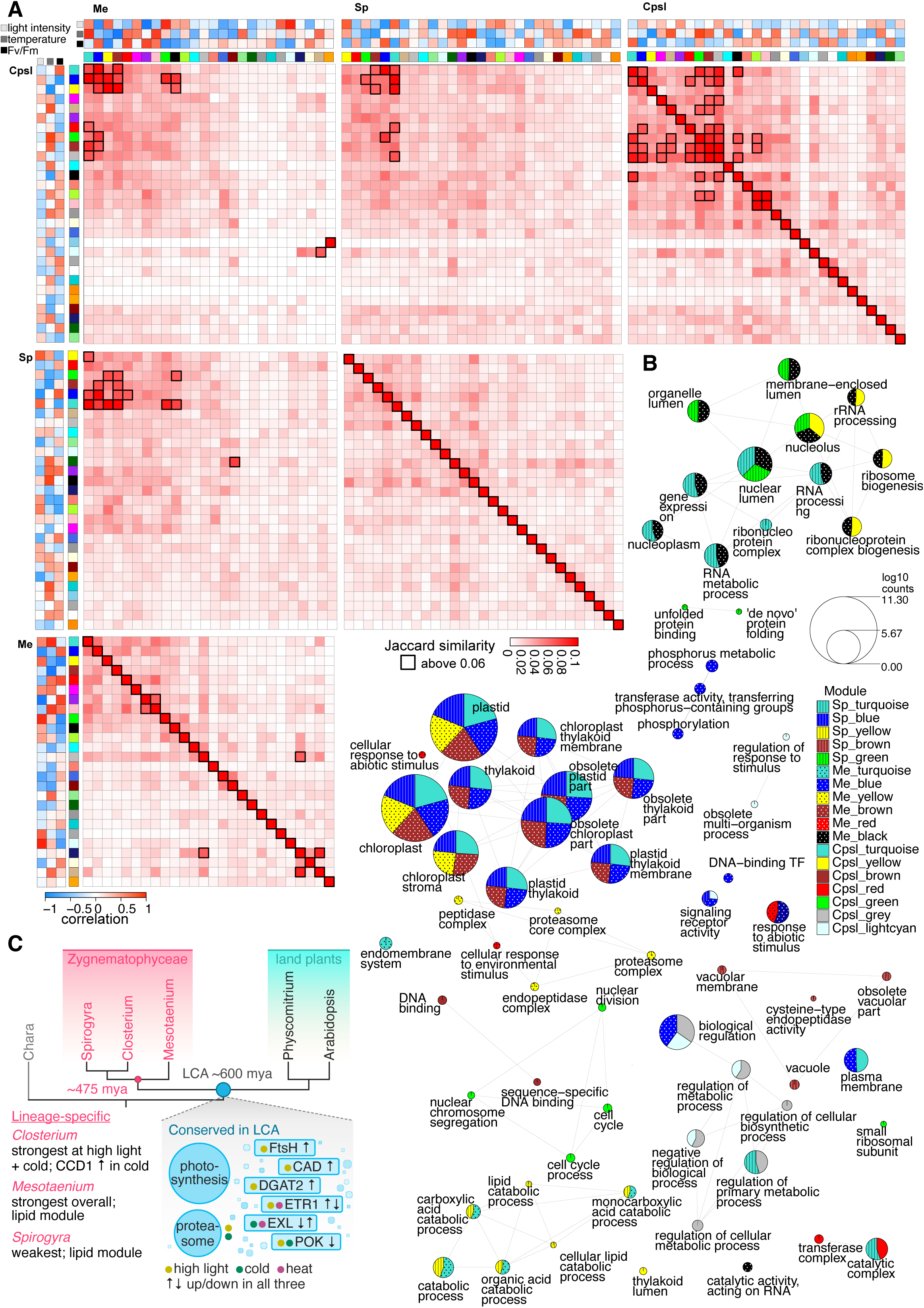
Cross-species comparison of co-expression networks reveals conserved programs. (A) Jaccard similarity of WGCNA modules from the gradient experiments of *Spirogyra pratensis* (Sp), *Closterium peracerosum–strigosum–littorale* complex (Cpsl), and *Mesotaenium endlicherianum* (Me), based on shared HOGs. Darker red indicates higher similarity; module pairs above an arbitrarily chosen threshold of 0.06 are marked. Heatmaps show module correlations with light intensity, temperature, and F_v_/F_m_. *Mesotaenium* and *Spirogyra* modules and trait correlations are from Dadras et al.^15^ and Goldbecker et al.^16^. (B) GO term overrepresentation analysis of modules with a similarity above 0.06, summarized at the HOG level. GO terms were assigned to a HOG only if shared by all three species (clusterProfiler compareCluster; pvalueCutoff = 0.05, pAdjustMethod = “BH”, qvalueCutoff = 0.5). The top five enriched GO terms per module are shown; edges connect terms with shared genes. (C) Summary model for the molecular response programs to light and temperature shared among (a) zygnematophytes, sharing a last common ancestor (LCA) about 475 million years ago, and zygnematophytes and land plants, sharing an LCA about 600 million years ago.

Although differences in network construction, paralogs within HOGs, and the arbitrary threshold limit comparative WGCNA, recovering the shared respiratory chain module supports the approach. Together, our data delineate the physiological limits of *Closterium* and a broad optimum at warm temperatures and low light. Across three zygnematophytes that diverged 475 million years ago, regulation of the photosynthetic apparatus and proteasomal protein degradation emerge as the most conserved stress programs, and many shared stress-responsive genes, including *ETR1*, *FtsH*, *CAD*, and *DGAT2*, retain their direction of regulation (Figure 4C). In contrast, the absence of conserved heat and cold modules suggests that zygnematophytes have wired their temperature responses in lineage-specific ways.

## RESOURCE AVAILABILITY

## Lead contact

Requests for further information and resources should be directed to and will be fulfilled by the lead contact, Jan de Vries

## Materials availability

This study did not generate new unique reagents.

## Data and code availability

- RNA-seq data have been deposited at NCBI under BioProject PRJNA1254125 and are publicly available as of the date of publication.
- All original code has been deposited on Zenodo and is publicly available at doi: 10.5281/zenodo.24834614 as of the date of publication.
- Any additional information required to reanalyze the data reported in this paper is available from supplementary material.

## ACKNOWLEDGMENTS

We thank Prof. T. Friedl from the Department of Experimental Phycology and Culture Collection of Algae (SAG) and René Heise at the University of Göttingen for their support. J.d.V. is grateful for funding by the German Research Foundation (DFG) grants 509535047 (VR 132/10-1) and 569599232 (VR 132/18-1) and the grants 440231723 (VR 132/4-1), 528076711 (VR 132/13-1) within the framework of the Priority Programme “MAdLand – Molecular Adaptation to Land: Plant Evolution to Change” (SPP 2237). J.d.V. further thanks the European Research Council for funding under the European Union’s Horizon 2020 research and innovation programme (Grant Agreement No. 852725; ERC-StG “TerreStriAL”) and the Horizon Europe programme (Grant Agreement No. 101230161; ERC-CoG “StreptoProgram”). E.S.G. and C.F.K are grateful for being supported through the International Max Planck Research School (IMPRS) for Genome Science within the framework of the ‘Göttingen Graduate Center for Neurosciences, Biophysics, and Molecular Biosciences’ (GGNB) at the University of Goettingen. C.F.K. further thanks the Rahn-Quade Foundation (Rahn-Quade-Stiftung Förderung zusätzliche Sachmittel T0381/49228/26).

## AUTHOR CONTRIBUTIONS

Conceptualization, E.S.G., J.d.V.; data curation, E.S.G., A.B.; investigation, E.S.G., A.B., T.D., T.P., M.S., S.R., C.F.K., S.A-B., and J.d.V.; experimental design, E.S.G., T.D., C.F.K., and J.d.V; experimental work, T.D., T.P., M.L., M.S., S.R., and C.F.K.; resources, S.A-B. and J.d.V.; writing – original draft, E.S.G. and J.d.V.; writing – review and editing, all authors; visualization, E.S.G and J. d.V.; funding acquisition, J.d.V.

## DECLARATION OF INTERESTS

The authors declare no competing interests.

## SUPPLEMENTAL INFORMATION

Supplemental Figures S1–S4

Supplemental Tables

Supplemental Document S1

## METHODS

## KEY RESOURCES TABLE

| **REAGENT or RESOURCE** | **SOURCE** | **IDENTIFIER** |
|---|---|---|
| **Critical commercial assays** |  |  |
| Spectrum Plant Total RNA Kit | Sigma-Aldrich |  |
| DNase I | Thermo Fisher Scientific |  |
| **Deposited data** |  |  |
| RNA-seq data, *Closterium* gradient experiment | This paper | NCBI BioProject: PRJNA1254125 |
| RNA-seq data and WGCNA modules, *Mesotaenium endlicherianum* | Dadras et al.<sup>15</sup> | NCBI BioProject: PRJNA832564 |
| RNA-seq data and WGCNA modules, *Spirogyra pratensis* | Goldbecker et al.<sup>16</sup> | NCBI BioProject: PRJNA1110855 |
| **Experimental models: Organisms/strains** |  |  |
| *Closterium peracerosum–strigosum–littorale* complex, strain NIES-68 | NIES Microbial Culture Collection, Japan | NIES-68 |
| *Mesotaenium endlicherianum* SAG 12.97 (data only) | SAG Culture Collection of Algae, Göttingen | SAG 12.97 |
| *Spirogyra pratensis* MZCH 10213 (data only) | Microalgae and Zygnematophyceae Collection Hamburg (MZCH), Germany | MZCH 10213 |
| **Software and algorithms** |  |  |
| Trimmomatic v0.39 | Bolger et al.<sup>83</sup> | http://www.usadellab.org/cms/?page=trimmomatic |
| FastQC v0.12.1 | Andrews | https://www.bioinformatics.babraham.ac.uk/projects/fastqc/ |
| MultiQC v1.16 | Ewels et al.<sup>84</sup> | https://github.com/MultiQC/MultiQC |
| kallisto v0.48.0 | Bray et al.<sup>85</sup> | https://github.com/pachterlab/kallisto |
| Snakemake v9.25.1 | Mölder et al.<sup>86</sup> | https://snakemake.github.io |
| R v4.6.1 | R Core Team | https://www.r-project.org/ |
| tximport v1.40.0 | Soneson et al.<sup>87</sup> | https://bioconductor.org/packages/release/bioc/html/tximport.html |
| edgeR v4.10.3 | Chen et al.<sup>88</sup> | https://bioconductor.org/packages/release/bioc/html/edgeR.html |
| qsmooth v1.28.0 | Hicks et al.<sup>89</sup> | https://bioconductor.org/packages/release/bioc/html/qsmooth.html |
| limma v3.68.5 | Ritchie et al.<sup>90</sup> | https://bioconductor.org/packages/release/bioc/html/limma.html |
| WGCNA v1.74 | Langfelder and Horvath<sup>91</sup> | https://cran.r-project.org/package=WGCNA |
| igraph v2.3.3 | Csárdi and Nepusz<sup>92</sup> | https://cran.r-project.org/package=igraph |
| pheatmap v1.0.13 | Kolde<sup>93</sup> | https://cran.r-project.org/package=pheatmap |
| eggNOG-mapper v2.1.12 | Cantalapiedra et al.<sup>94</sup> | https://github.com/eggnogdb/eggnog-mapper |
| clusterProfiler v4.20.0 | Wu et al.<sup>95</sup> | https://bioconductor.org/packages/release/bioc/html/clusterProfiler.html |
| enrichplot v1.32.0 | Yu et al.<sup>96</sup> | https://bioconductor.org/packages/release/bioc/html/enrichplot.html |
| ggplot2 v4.0.3 | Wickham<sup>97</sup> | https://ggplot2.tidyverse.org |
| tidyverse v2.0.0 | Wickham<sup>98</sup> | https://tidyverse.org/packages/ |
| OrthoFinder | Emms and Kelly<sup>99,100</sup> | https://github.com/OrthoFinder/OrthoFinder |
| BLASTP v2.17.0 | Camacho et al.<sup>101</sup> | https://blast.ncbi.nlm.nih.gov/ |
| Easel (HMMER) | Eddy<sup>102</sup> | https://github.com/EddyRivasLab/easel |
| MAFFT v7.525 | Katoh and Standley<sup>103</sup> | https://mafft.cbrc.jp/alignment/software/ |
| IQ-TREE v3.0.1 | Wong et al.<sup>104</sup> | http://www.iqtree.org |
| iTOL | Letunic et al.<sup>105</sup> | https://itol.embl.de |
| ImagingWinGigE v2.32 | Walz | https://www.walz.com |
| GRYPHAX microscope camera software | JENOPTIK | https://www.jenoptik.com |
| **Other** |  |  |
| IMAGING-PAM M-series, maxi version (IMAG-MAX/L) with IMAG-K5 camera | Walz, Germany | N/A |
| Olympus BX-60 microscope with DIC and PROKYON camera | Olympus, Japan; JENOPTIK, Germany | N/A |
| Epoch microplate reader | BioTek Instruments, USA | N/A |
| Tissue culture test plates, 12 wells | TPP, Switzerland | Cat# 92412 |
| Micropore surgical tape | 3M, Germany | N/A |
| BioMasher disposable homogenizer and PowerMasher II | Nippi Inc., Japan | N/A |
| NovaSeq X Plus sequencing (Novogene) | Novogene, Germany | N/A |

## EXPERIMENTAL MODEL AND STUDY PARTICIPANT DETAILS

### Algal strain and culture conditions

*Closterium peracerosum–strigosum–littorale* complex strain NIES-68 (https://mcc.nbrp.jp/strainList.do?strainId=244&strainNumberEn=NIES-68) was obtained from the Microbial Culture Collection of the National Institute for Environmental Studies (NIES, Japan). Stock cultures were maintained in C medium^106^ under a 16:8 h light:dark cycle at a light intensity of 25–30 µmol photons m⁻² s⁻¹. For the experiment, 2 L of NIES-68 were grown for 21 days in aerated glass culture flasks (SCHOTT, Germany) at 60–80 µmol photons m⁻² s⁻¹.

## METHOD DETAILS

### Gradient table experiment

To adjust the light and temperature treatments, two preliminary runs were performed. The first run, following Dadras et al.^15^, resulted in the absence of living cells at light intensities of 300–520 µmol photons m⁻² s⁻¹ and in the formation of giant cells. In the second run, light intensity was decreased to approximately 250 µmol photons m⁻² s⁻¹ and the maximum temperature was set to 39°C, which resulted in cell death at 37°C and above. Doubling the concentration of macroelements (called 2C medium) decreased the number of giant cells in the culture.

For the experiment, 2 L of exponentially growing culture in 2C medium were distributed into 43 12-well plates (TPP, Switzerland) at 2.5 mL per well. Plates were sealed with Micropore surgical tape (3M, Germany) to minimize evaporation, placed on the gradient table, and treated continuously for 72 h. Three independent experimental runs were performed. Before the experiment, cell density was determined as absorbance at 750 nm (Epoch microplate reader, BioTek Instruments, USA): run 1, 0.27–0.30; run 2, 0.21–0.25; run 3, 0.17–0.21. The experiment comprised 42 conditions from the full factorial combination of six light intensities (24.91–255.15 µmol photons m⁻² s⁻¹) and seven temperatures (8–36°C) (Figure S1), each with three biological replicates, for a total of 126 samples. Plates were assigned to positions on the gradient table in randomized order to minimize positional effects. A control plate was incubated in parallel under standard conditions (20°C, 25-30 µmol photons m⁻² s⁻¹, and 16:8 h light:dark cycle). Cultures were harvested 72 h after the onset of treatment.

For RNA extraction, 400 µL were taken from every well after homogenizing the cells by pipetting up and down twice, i.e., 4.8 mL per condition (pooling 0.4 mL from each of the 12 wells for each of the 42 conditions and the control). Samples were centrifuged for 5 min at 20 °C and 4,000 rpm, the supernatant was removed, and the pellet was frozen at −80°C.

### Chlorophyll fluorescence measurements

F_v_/F_m_ was measured with the maxi version of the IMAGING-PAM (IMAG-MAX/L, M-series, Walz, Germany) equipped with an IMAG-K5 CCD camera and controlled by ImagingWinGigE (v2.32). The 12-well plates were dark-adapted for 10–30 min and measured without lids. A saturation pulse (intensity 3) was applied with measuring light 1, gain 3, and damping 2; mean over AOI (area of interest) was turned off, and no special saturation pulse routine was applied to modify the signal-to-noise ratio.

### Microscopy

Micrographs were obtained with an Olympus BX-60 microscope (Olympus, Japan) with differential interference contrast, equipped with a PROKYON camera and GRYPHAX software (JENOPTIK AG, Jena, Germany). All replicates from the table were examined 72– 89 h after the onset of treatment.

### Apocarotenoid measurements

Hexaplicates from the extreme corners of the gradient table (low light–cold, sample 6; high light–cold, samples 1 and 7; low light–heat, samples 36 and 42; high light–heat, samples 31 and 37; Figure S1) and control samples were frozen in liquid nitrogen and lyophilized for two days until dry, and dry weight was determined. Samples were weighed (10 mg) into 1.5 mL microcentrifuge tubes. Each sample was spiked with 2 ng of deuterium-labeled apocarotenoid internal standard mixture and extracted twice with 1.4 mL methanol containing 0.1% (w/v) butylated hydroxytoluene (BHT)^107^. Each extraction involved vortexing for 2 min, orbital shaking at 4 °C for 10 min, and sonication in an ice-cooled ultrasonic bath for 10 min, followed by centrifugation at 14,000 rpm for 5 min at 4 °C. Combined supernatants were evaporated to dryness under nitrogen, reconstituted in 120 µL of acetonitrile, and filtered through 0.22 PTFE membranes^108^. LC-MS/MS analysis was performed using UHPLC system coupled to a mass spectrometer equipped with a heated electrospray ionization source (Thermo Fisher Scientific). Chromatographic separation was achieved using an ACQUITY BEH UPLC C18 column (100 x 2.1 mm, 1.7 µm, Waters) and data were acquired in positive ionization using our previous method^107,108^.

### RNA extraction and sequencing

Total RNA was extracted using the Spectrum Plant Total RNA Kit (Sigma-Aldrich, STRN50) according to the manufacturer’s protocol. Frozen biomass was transferred to sterile disposable 1.5 mL BioMasher homogenizers (Nippi Inc., Japan) containing 750 µL lysis buffer and homogenized for 30–40 s with a PowerMasher II (Nippi Inc., Japan) until cells were completely disrupted, followed by sonication for 3 min. All samples were treated with DNase I (Thermo Fisher Scientific, Waltham, MA, USA) according to the manufacturer’s protocol. RNA quantity and purity were assessed by NanoDrop spectrophotometry (260/280 and 260/230 ratios). Samples were shipped on dry ice to Novogene (Munich, Germany), where quality was checked with a Bioanalyzer (Agilent Technologies, Santa Clara, CA, USA). Stranded libraries were prepared using second-strand dUTP quenching and sequenced on a NovaSeq X Plus.

### RNA-seq data processing

Paired-end reads were trimmed using Trimmomatic^83^ v0.39(ILLUMINACLIP:adapter.fasta:2:30:10:2:True LEADING:26 TRAILING:26 SLIDINGWINDOW:4:20 MINLEN:36; adapter sequences are shown in the Supplemental Table). Quality control was performed with FastQC v0.12.1 and MultiQC v1.16. Processed reads were pseudoaligned to the transcriptome using kallisto v0.48.0; these steps were organized in a Snakemake pipeline (v9.25.1). Transcript-level estimates were imported into R v4.6.1 with tximport v1.40.0, transformed to counts, and aggregated to gene level. Counts per million (CPM) were calculated with edgeR v4.10.3; lowly expressed genes were removed (retaining genes with CPM > 1 in at least three samples), and the data were normalized by smooth quantile normalization with qsmooth v1.28.0. The mean-variance relationship was modeled with voom from limma v3.68.5. To identify outliers, samples were clustered by Euclidean distance using the R stats package; based on this, sample CL3_37 was removed. Data spread was assessed by principal component analysis with prcomp (Figures 1E). Plots were generated with ggplot2 v4.0.3, and tidyverse v2.0.0 was used for data management.

### Weighted gene co-expression network analysis

WGCNA^91^ was performed with the WGCNA package v1.74 on qsmooth-normalized, log□ - transformed counts from the gradient experiment, excluding the poor-quality sample CL3_37. Additional outlier samples were removed at Zk < −5. Modules were identified with the dynamic tree cut algorithm using a signed network, biweight midcorrelation (“bicor”), a maximum proportion of outliers of 0.05, a minimum module size of 30, a soft-thresholding power β = 21, and a merging threshold of 0.25 (Document S1). This yielded 28 co-expression modules and 1,756 unassigned genes (“grey” module). Gene significance (correlation of gene expression with experimental traits) and module membership (kME, correlation of gene expression with module eigengenes) were calculated (Document S1). Hub genes were defined as the 20 genes with the highest intramodular connectivity (kWithin). Networks were plotted with igraph v2.3.3. Hub genes were annotated with the best-matching *Arabidopsis* ortholog(s) from their HOG.

### Orthology inference

Hierarchical orthogroups (HOGs) were taken from the OrthoFinder analysis of Goldbecker et al.^16^.

### Comparative transcriptomics

RNA-seq data of *Mesotaenium endlicherianum* SAG 12.97 and *Spirogyra pratensis* MZCH 10213 were taken from Dadras et al.^15^ and Goldbecker et al.^16^, respectively; growth conditions and RNA extraction are described there. DEGs were recalculated with the workflow described below. For *Mesotaenium*, for which no externally grown controls exist, the table sample at 21.14 µmol photons m⁻² s⁻¹ and 19.7°C served as control. *Mesotaenium* annotation version 2 was used, see Dadras et al.^15^. All experiments were performed on the same gradient table set-up, but light intensities and temperatures differed slightly for *Closterium*. Data were therefore grouped into three light intensity and three temperature bins (Figure 3B), and the resulting nine bins were used to aggregate F_v_/F_m_ values and the average number of DEGs per species and to identify HOGs differentially regulated in the same bins in all three species. Because HOGs can contain multiple gene copies, a HOG could be counted as both up- and downregulated within the same bin.

### Comparison of co-expression modules

WGCNA modules from Dadras et al.^15^ and Goldbecker et al.^16^ were compared with the *Closterium* modules at the HOG level using Jaccard similarity, and heatmaps were plotted with pheatmap v1.0.13. Correlations with light intensity, temperature, and F_v_/F_m_ were taken from the respective publications.

### Functional annotation and GO term overrepresentation analysis

GO terms for *Closterium*, *Spirogyra*, and *Mesotaenium* were assigned with eggNOG-mapper v2.1.12 (emapper.py -m diamond --itype proteins --dmnd_iterate yes --dbmem --evalue 1e-10 --sensmode ultra-sensitive --tax_scope 33090 --dmnd_db eggnog-mapper-data/viridiplantae.dmnd). GO overrepresentation analysis was performed with the enricher function of clusterProfiler v4.20.0 (pvalueCutoff = 0.05, qvalueCutoff = 0.2), and biological themes were compared with compareCluster (pvalueCutoff = 0.05, pAdjustMethod = “BH”, qvalueCutoff = 0.2). Plots were generated with emapplot or dotplot from enrichplot v1.32.0. As background, we used all *Closterium* genes with GO annotation passing the expression filter for DEG enrichment, and all *Closterium* genes with GO annotation used as WGCNA input for module enrichment. For cross-species analyses, HOGs were annotated with GO terms by consolidating the annotations of the three species; a GO term was assigned to a HOG only if present in all three species, so that only shared HOG–GO term relationships were retained. All GO-annotated HOGs served as background for comparative HOG expression analysis, and all annotated HOGs present in any WGCNA module for comparative module enrichment.

### Gene family analysis

Gene trees were constructed by BLASTP v2.17.0 searches with default parameters against the proteomes used for the OrthoFinder analysis, using *Arabidopsis thaliana* protein sequences as queries. Sequences were extracted by gene ID with Easel (HMMER), aligned with MAFFT v7.525 using default parameters, and phylogenies were inferred with IQ-TREE v3.0.1 (-nt 5 -st AA -m TEST -msub nuclear -alrt 1000 -bb 1000 --weighted-perturbation), calculating SH-aLRT and 1,000 ultrafast bootstrap replicates with ModelFinder; the weighted-perturbation option was used to improve computing speed. Trees were visualized with iTOL.

## QUANTIFICATION AND STATISTICAL ANALYSIS

For photophysiology, F_v_/F_m_ values were tested for normality using a Shapiro-Wilk test and analyzed with a Kruskal-Wallis test with Bonferroni correction for multiple testing. Groups were considered different at p < 0.001 (Figure 1C).

For statistical analysis of apocarotenoid profiles, samples from 8°C and 13°C at 255 µmol photons m⁻² s⁻¹, from 32°C and 36°C at 255 µmol photons m⁻² s⁻¹, and from 32°C and 36°C at 25 µmol photons m⁻² s⁻¹ were merged, yielding four treatment groups plus controls. Normality was tested with a Shapiro-Wilk test, followed by a Kruskal-Wallis rank sum test and Dunn’s multiple comparisons test (Holm correction). Treatment groups were considered significantly different from the control at p < 0.05 (Figure 1D).

For differential gene expression analysis, the triplicates at 36°C and 255 µmol photons m⁻² s⁻¹ (CL1_37, CL2_37, CL3_37) were excluded because of the poor quality of CL3_37. The remaining samples, representing 41 conditions, were compared with controls grown at 20°C and 20 µmol photons m⁻² s⁻¹. DEGs were identified with the decideTests function (method = “global”) of limma, using |log fold change| > 1 and Benjamini-Hochberg-adjusted p ≤ 0.01 as thresholds (Figure 1F). Replicate numbers (n = 3 biological replicates per condition unless stated otherwise) are given in the figure legends.

## Notes

### Competing Interest Statement

The authors have declared no competing interest.

