## Supplemental Document S1 for "Unified bifactorial gradients reveal conserved response programs of divergent zygnematophytes"

**Supplementary Document**

**Supplementary Information S1: Impact of filtering and qsmooth normalization on RNA-seq data.**

**Supplementary Information S2: Hierarchical clustering of RNA-seq samples.**

**Supplementary Information S3: PCA ‘small multiples’ plot coloured by light intensity.**

**Supplementary Information S4: PCA ‘small multiples’ plot coloured by biological replicate.**

**Supplementary Information S5: PCA ‘small multiples’ plot coloured by temperature.**

**Supplementary Information S6: Volcano plots of differential gene expression across the *Closterium* gradient table.**

**Supplementary Information S7: Choice of the soft-thresholding power for the *Closterium* WGCNA.**

**Supplementary Information S8: Gene clustering dendrogram and module assignment of the *Closterium* WGCNA.**

**Supplementary Information S9: Module membership versus gene significance for F_v_/F_m_.**

**Supplementary Information S10: Module membership versus gene significance for light intensity.**

**Supplementary Information S11: Module membership versus gene significance for temperature.**

**Supplementary Information S12: Gene significance for F_v_/F_m_ across WGCNA modules.**

**Supplementary Information S13: Gene significance for light intensity across WGCNA modules.**

**Supplementary Information S14: Gene significance for temperature across WGCNA modules.**

**Supplementary Information S15: GO-term over-representation analysis of *Closterium* WGCNA modules, part 1.**

**Supplementary Information S16: GO-term over-representation analysis of *Closterium* WGCNA modules, part 2.**

**Supplementary Information S17: Expression of *Closterium* REVEILLE genes across the gradient table.**

**Supplementary Information S18: Expression of *Closterium* EXORDIUM-LIKE genes across the gradient table.**

**Supplementary Information S19: Expression of *Closterium* BBX genes across the gradient table.**

**Supplementary Information S20: Expression of *Closterium* Copia-like transposable elements across the gradient table, part 1.**

**Supplementary Information S21: Expression of *Closterium* Copia-like transposable elements across the gradient table, part 2.**

**Supplementary Information S22: Expression of *Closterium* Copia-like transposable elements across the gradient table, part 3.**

**Supplementary Information S23: Expression of *Closterium* Copia-like transposable elements across the gradient table, part 4.**

**Supplementary Information S24: Phylogeny of carotenoid cleavage dioxygenases (CCDs) including CCD1.**

**Supplementary Information S25: Phylogeny of EXORDIUM and EXORDIUM-LIKE (EXL) proteins.**

**Supplementary Information S26: Phylogeny of REVEILLE (RVE) and related MYB proteins.**

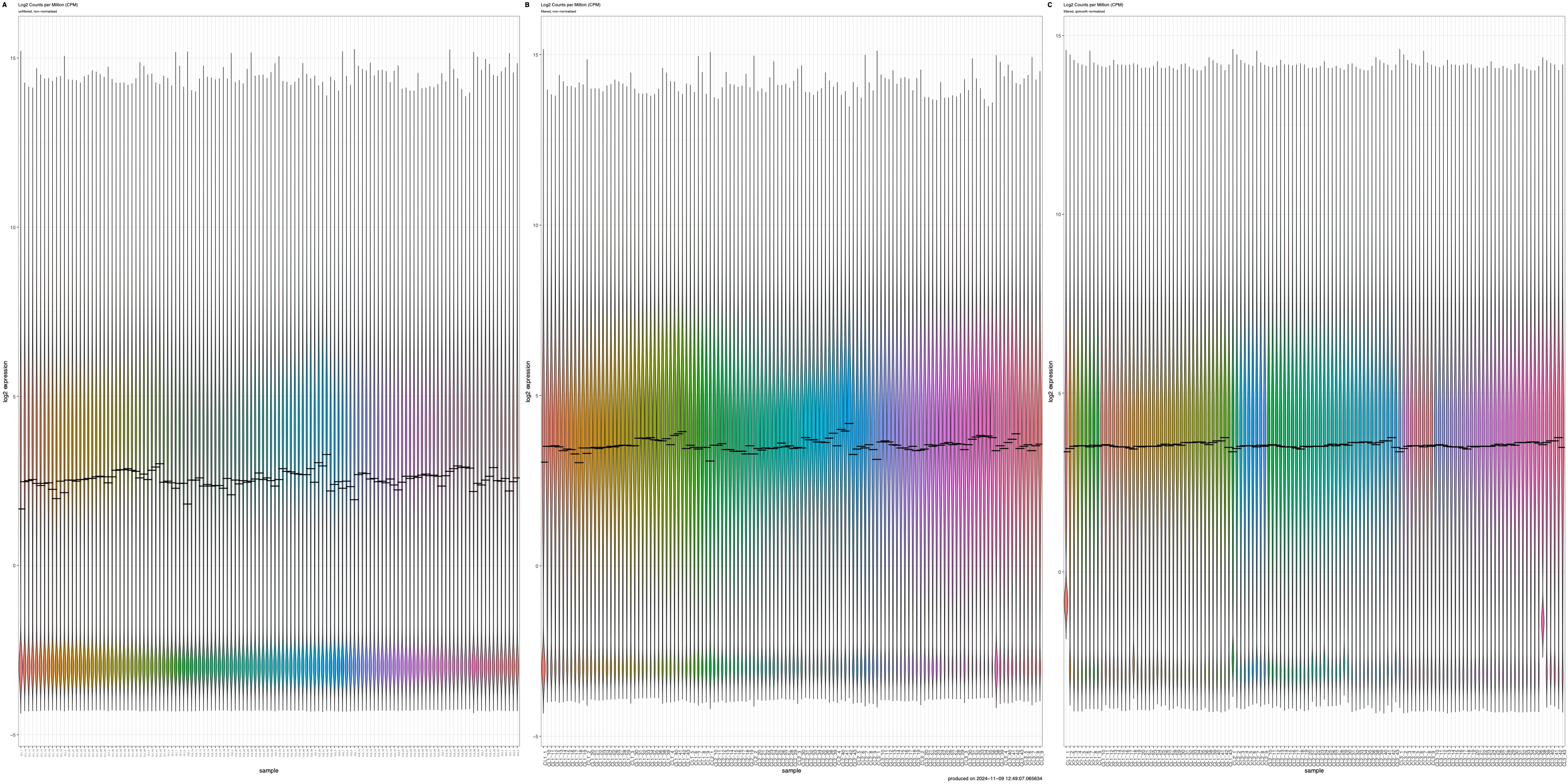

**Supplementary Information S1: Impact of filtering and qsmooth normalization on RNA-seq data.** Violin plots of log_2_-transformed counts per million (CPM) for all RNA-seq samples (x-axis; CL1–CL3 denote biological replicates 1–3, followed by the sample position on the gradient table, see Supplementary Figure S1). (A) Unfiltered, non-normalized data. (B) Data after filtering of lowly expressed genes, non-normalized. (C) Filtered data after qsmooth normalization. Black horizontal bars mark the median of each sample; colours distinguish samples.

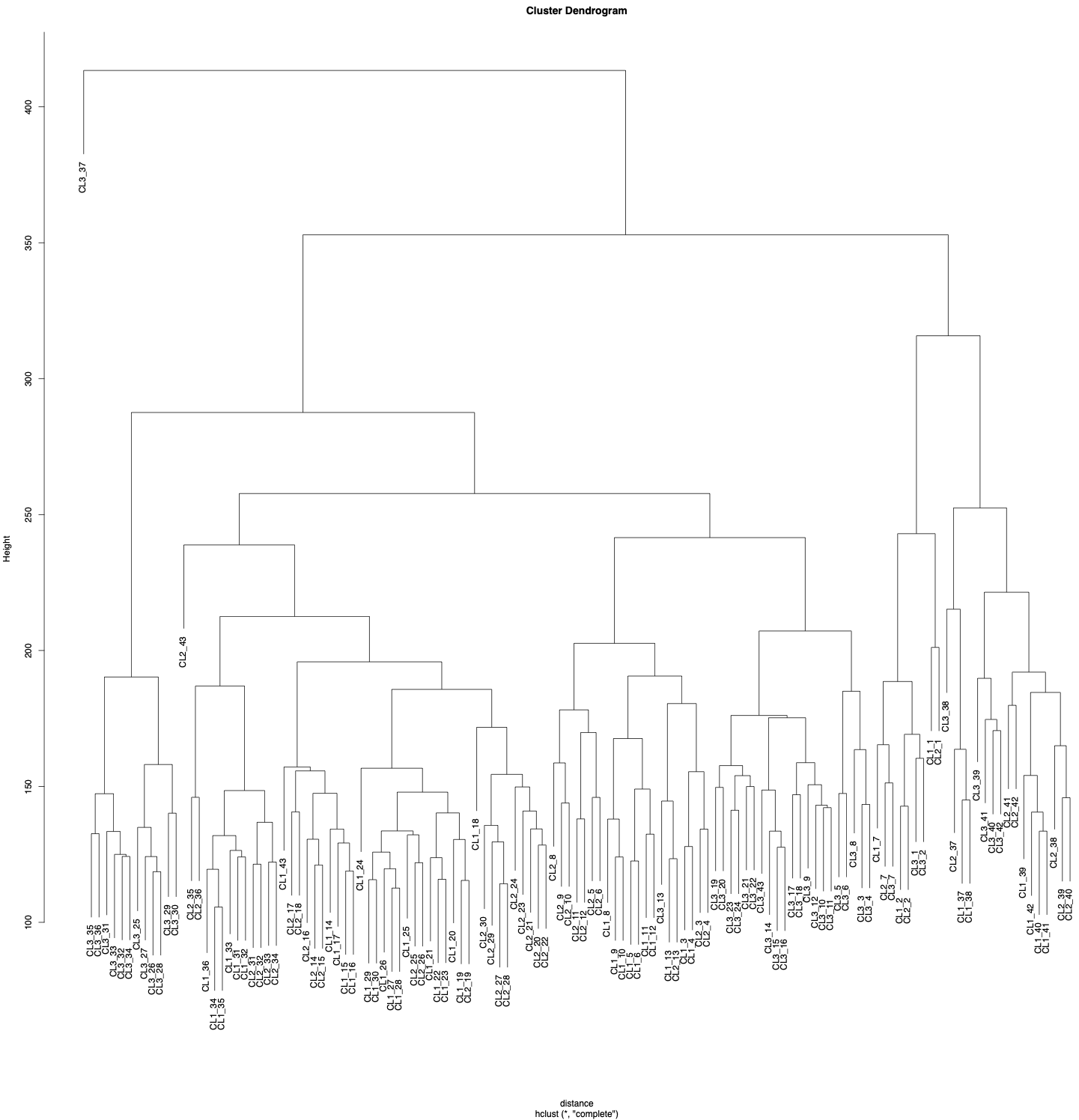

**Supplementary Information S2: Hierarchical clustering of RNA-seq samples.** Cluster dendrogram of all RNA-seq samples based on between-sample distances of the normalized expression data, computed with complete linkage (hclust). Sample names give the biological replicate (CL1–CL3) and the sample position on the gradient table (1–43; see Supplementary Figure S1). Sample CL3_37 (255 µmol photons m^−2^ s^−1^, 36 °C) forms a separate branch from all other samples.

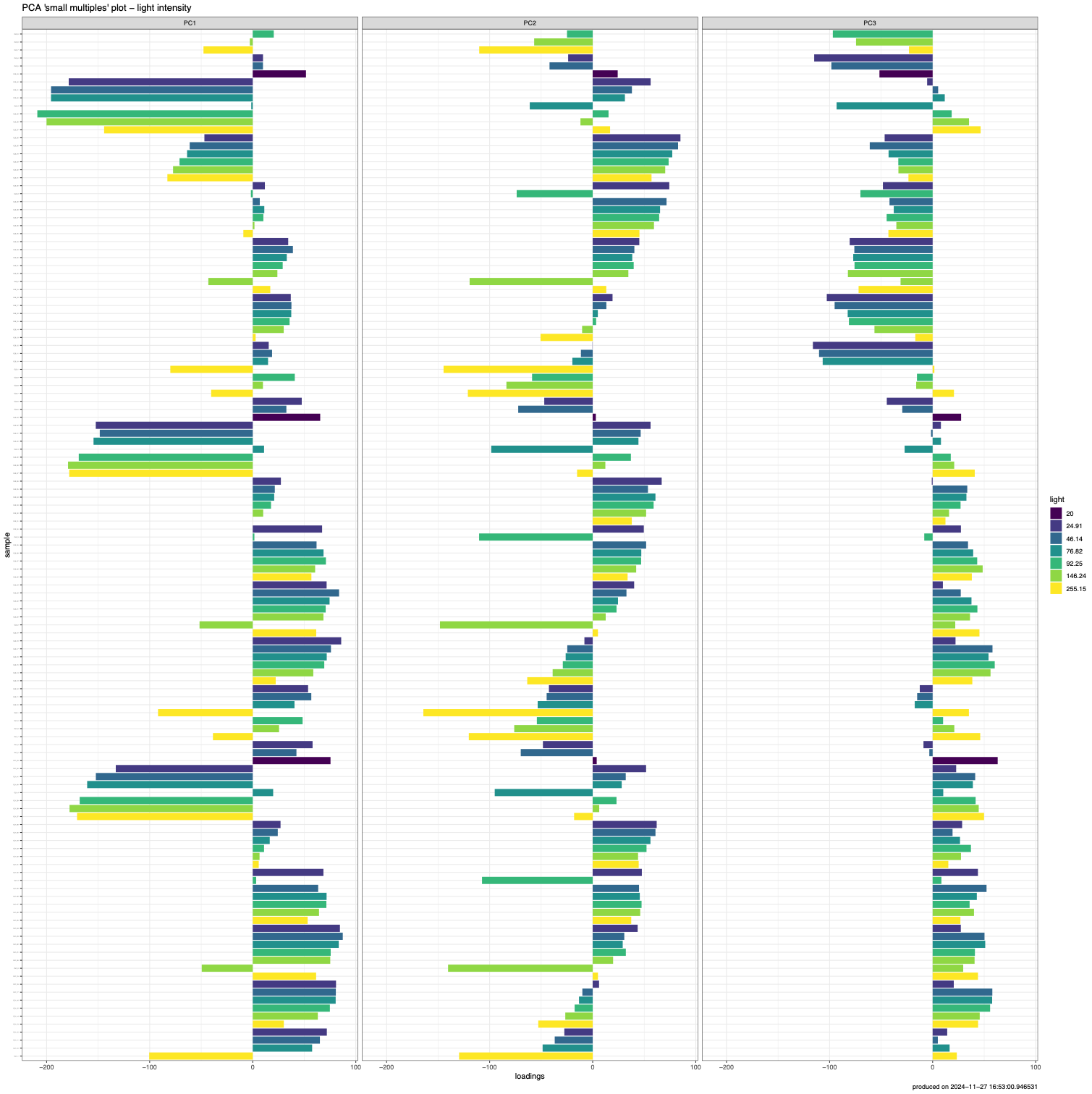

**Supplementary Information S3: PCA ‘small multiples’ plot coloured by light intensity.** Loadings of each RNA-seq sample (y-axis) on the first three principal components (PC1–PC3, panels) of the normalized expression data. Bars are coloured by the light intensity (µmol photons m^−2^ s^−1^) under which the sample was grown: 24.91, 46.14, 76.82, 92.25, 146.24 and 255.15 on the gradient table, and 20 for the control. Sample order is identical in Supplementary Information S3–S5.

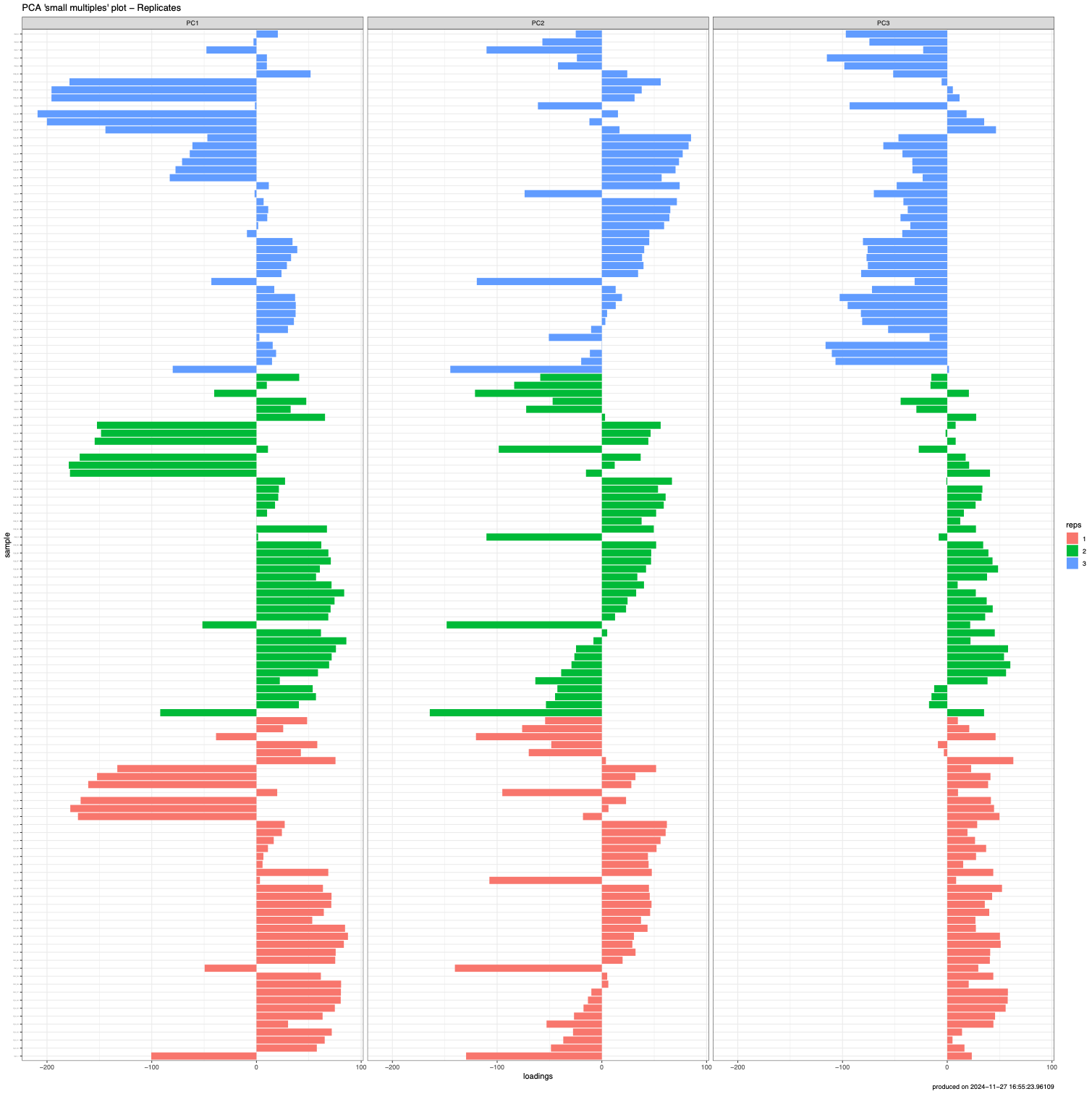

**Supplementary Information S4: PCA ‘small multiples’ plot coloured by biological replicate.** Same principal component analysis as in Supplementary Information S3, with bars coloured by biological replicate (1–3). x-axis: loadings on PC1–PC3 (panels); y-axis: samples.

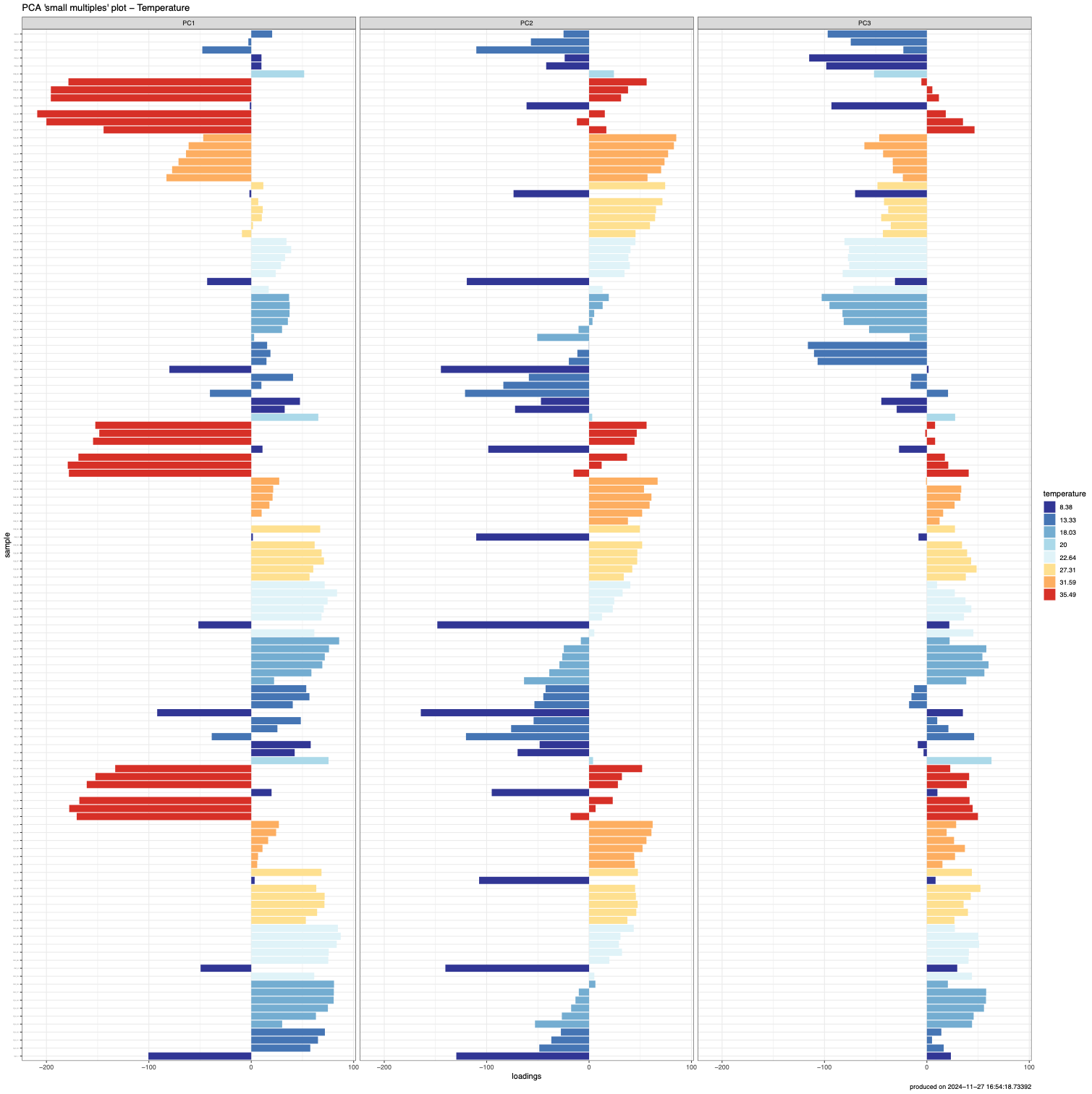

**Supplementary Information S5: PCA ‘small multiples’ plot coloured by temperature.** Same principal component analysis as in Supplementary Information S3, with bars coloured by growth temperature (°C): 8.38, 13.33, 18.03, 22.64, 27.31, 31.59 and 35.49 on the gradient table, and 20 for the control. x-axis: loadings on PC1–PC3 (panels); y-axis: samples.

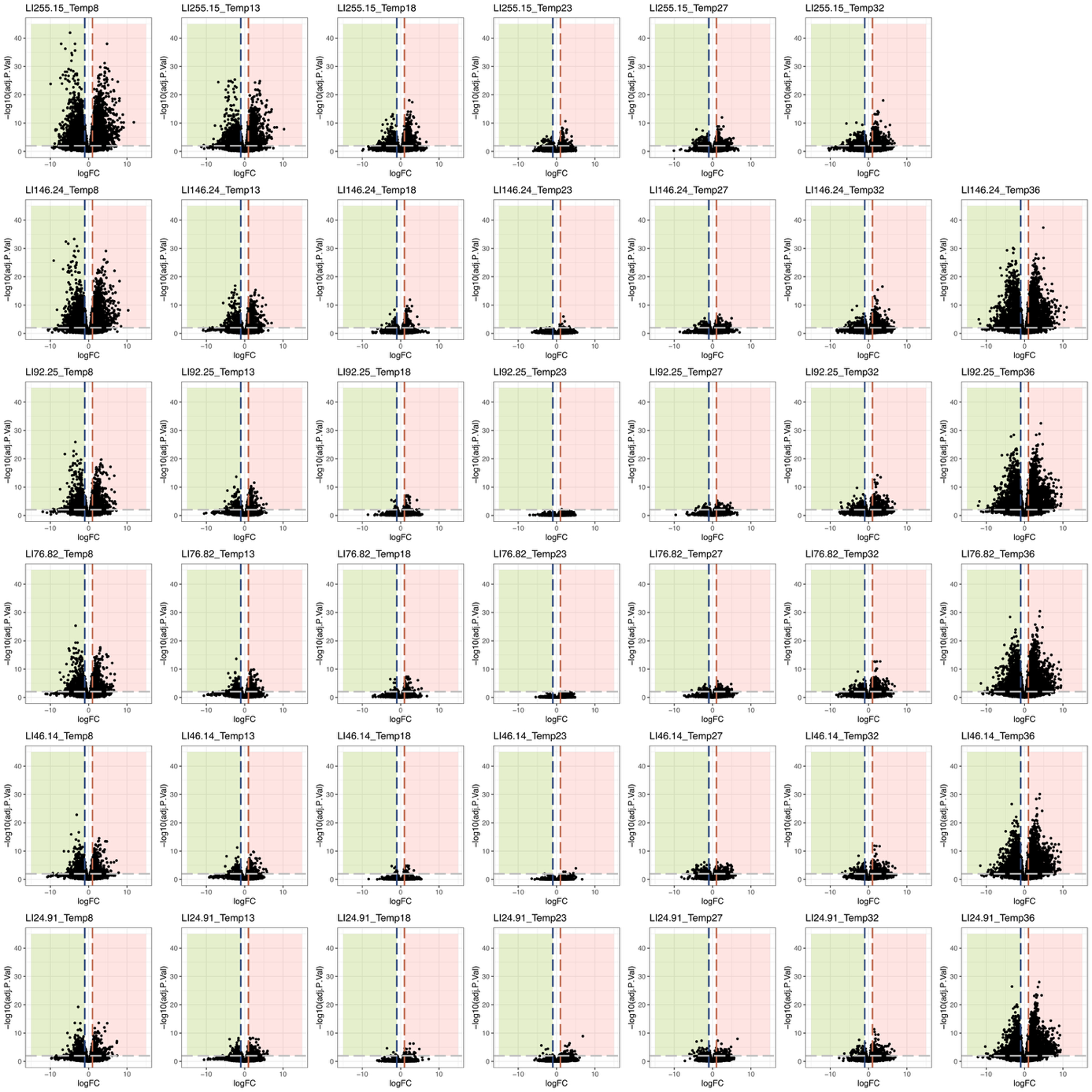

**Supplementary Information S6: Volcano plots of differential gene expression across the *Closterium* gradient table.** Each panel shows the comparison of one gradient-table condition against the control condition (20 °C, 20 µmol photons m^−2^ s^−1^); panel titles give the light intensity (LI, µmol photons m^−2^ s^−1^) and temperature (Temp, °C). Panels are arranged as on the gradient table, with light intensity decreasing from top to bottom and temperature increasing from left to right; no panel is shown for 255.15 µmol photons m^−2^ s^−1^/36 °C. x-axis: log_2_ fold change (logFC); y-axis: −log_10_ of the adjusted p-value. Dashed vertical lines mark logFC = −1 (blue) and logFC = 1 (red), and the grey dashed horizontal line marks an adjusted p-value of 0.01. Genes in the green and red shaded areas beyond these thresholds were considered significantly down- and upregulated, respectively.

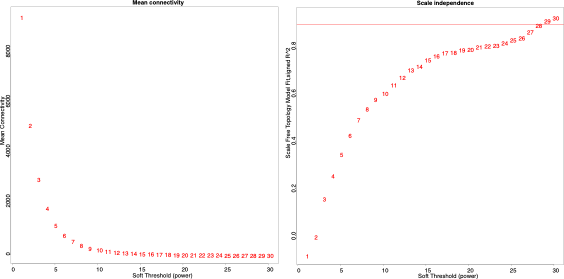

**Supplementary Information S7: Choice of the soft-thresholding power for the *Closterium* WGCNA.** Left: mean connectivity of the network versus the soft-thresholding power (1–30). Right: scale-free topology model fit (signed R^2^) versus the soft-thresholding power (1–30). The red horizontal line marks R^2^ = 0.9.

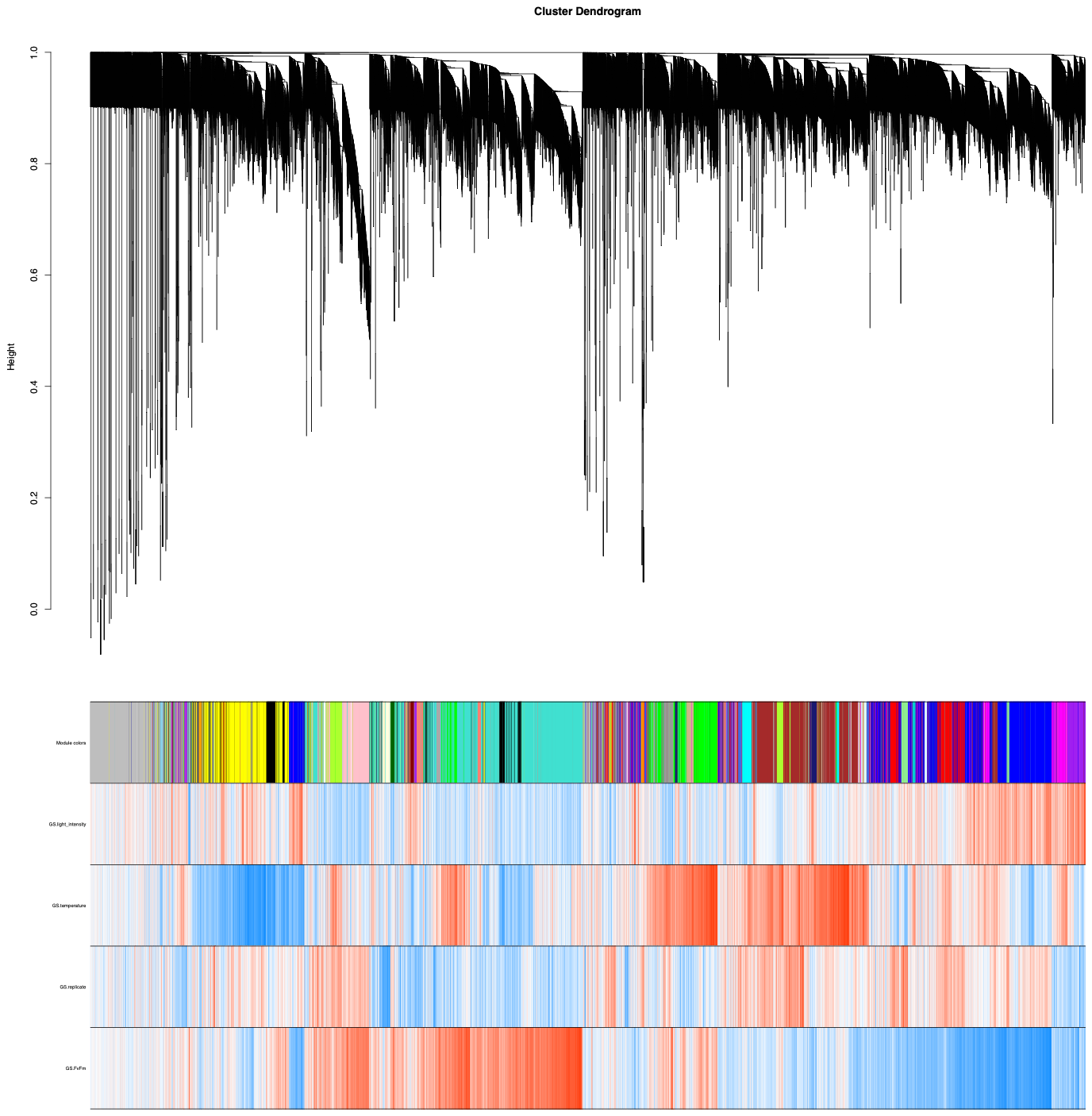

**Supplementary Information S8: Gene clustering dendrogram and module assignment of the *Closterium* WGCNA.** Top: hierarchical clustering dendrogram of all genes based on topological overlap dissimilarity. Below: co-expression module to which each gene was assigned (Module colors; grey = genes not assigned to any module) and gene significance (GS) of each gene for light intensity, temperature, replicate and F_v_/F_m_, plotted from positive (red) to negative (blue) correlation.

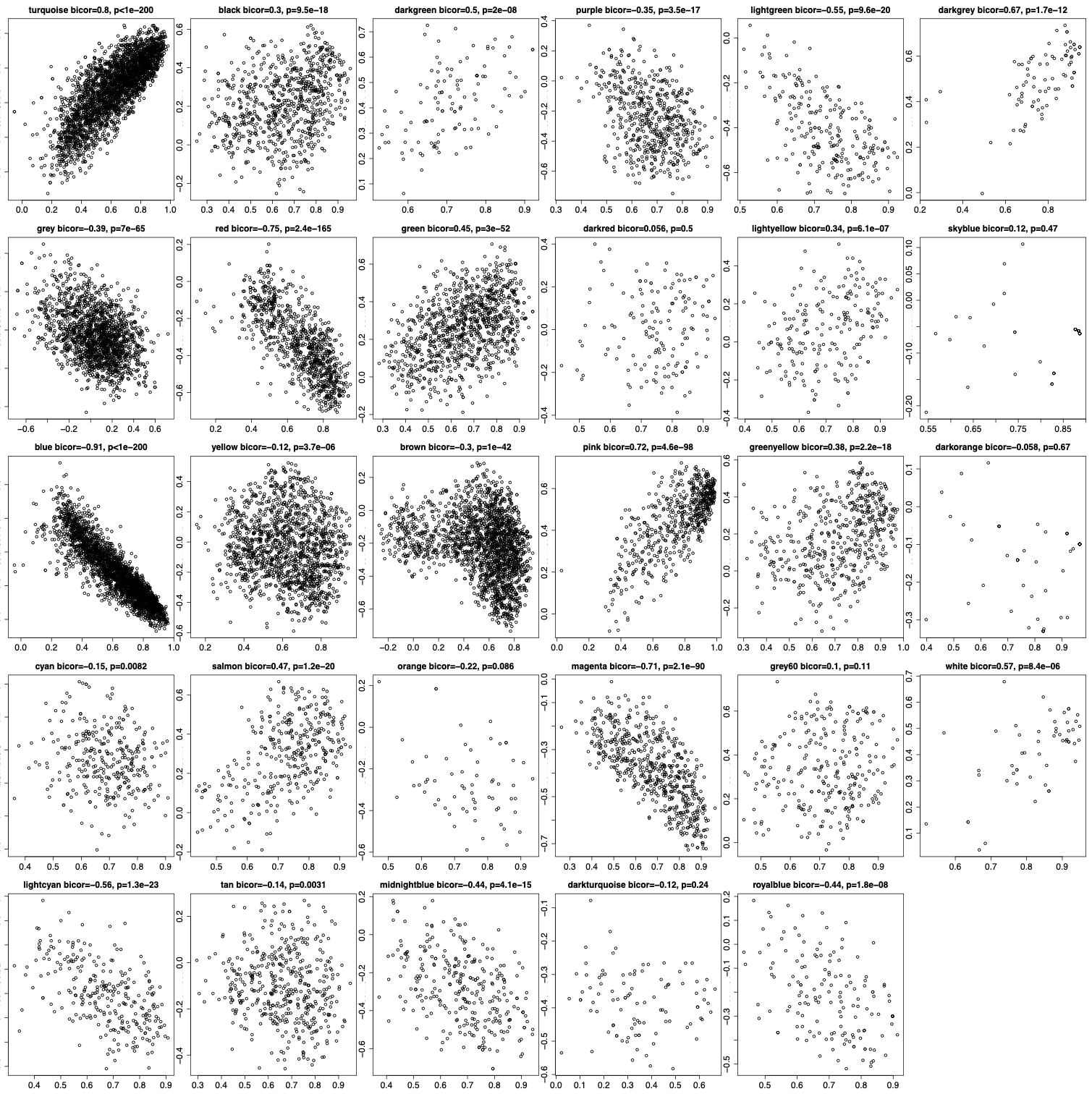

**Supplementary Information S9: Module membership versus gene significance for F_v_/F_m_.** Scatter plots of module membership (x-axis) versus gene significance for F_v_/F_m_ (y-axis) for all genes in each of the 29 modules of the *Closterium* WGCNA, including the grey module, which contains genes not assigned to any module. Each circle represents one gene. Panel titles give the module name, the biweight midcorrelation (bicor) between module membership and gene significance, and the corresponding p-value. Bicor was used as a robust measure of correlation in the co-expression analysis; exact p-values are shown unless p < 1e−200. Corresponds to Supplementary Figure S1 (bottom).

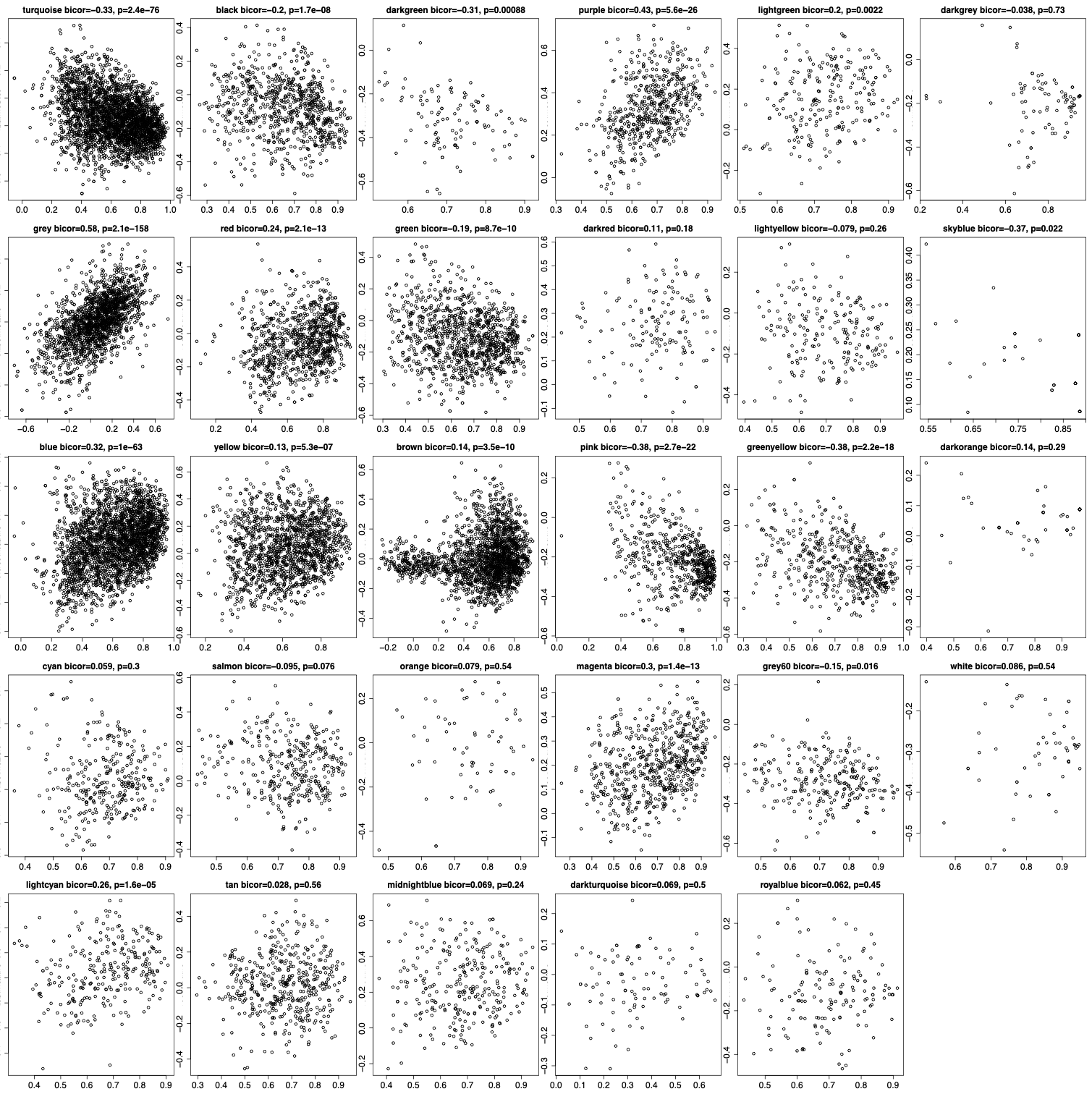

**Supplementary Information S10: Module membership versus gene significance for light intensity.** Scatter plots of module membership (x-axis) versus gene significance for light intensity (y-axis) for all genes in each of the 29 modules of the *Closterium* WGCNA, including the grey module, which contains genes not assigned to any module. Each circle represents one gene. Panel titles give the module name, the biweight midcorrelation (bicor) between module membership and gene significance, and the corresponding p-value. Bicor was used as a robust measure of correlation in the co-expression analysis; exact p-values are shown unless p < 1e−200. Corresponds to Supplementary Figure S1 (bottom).

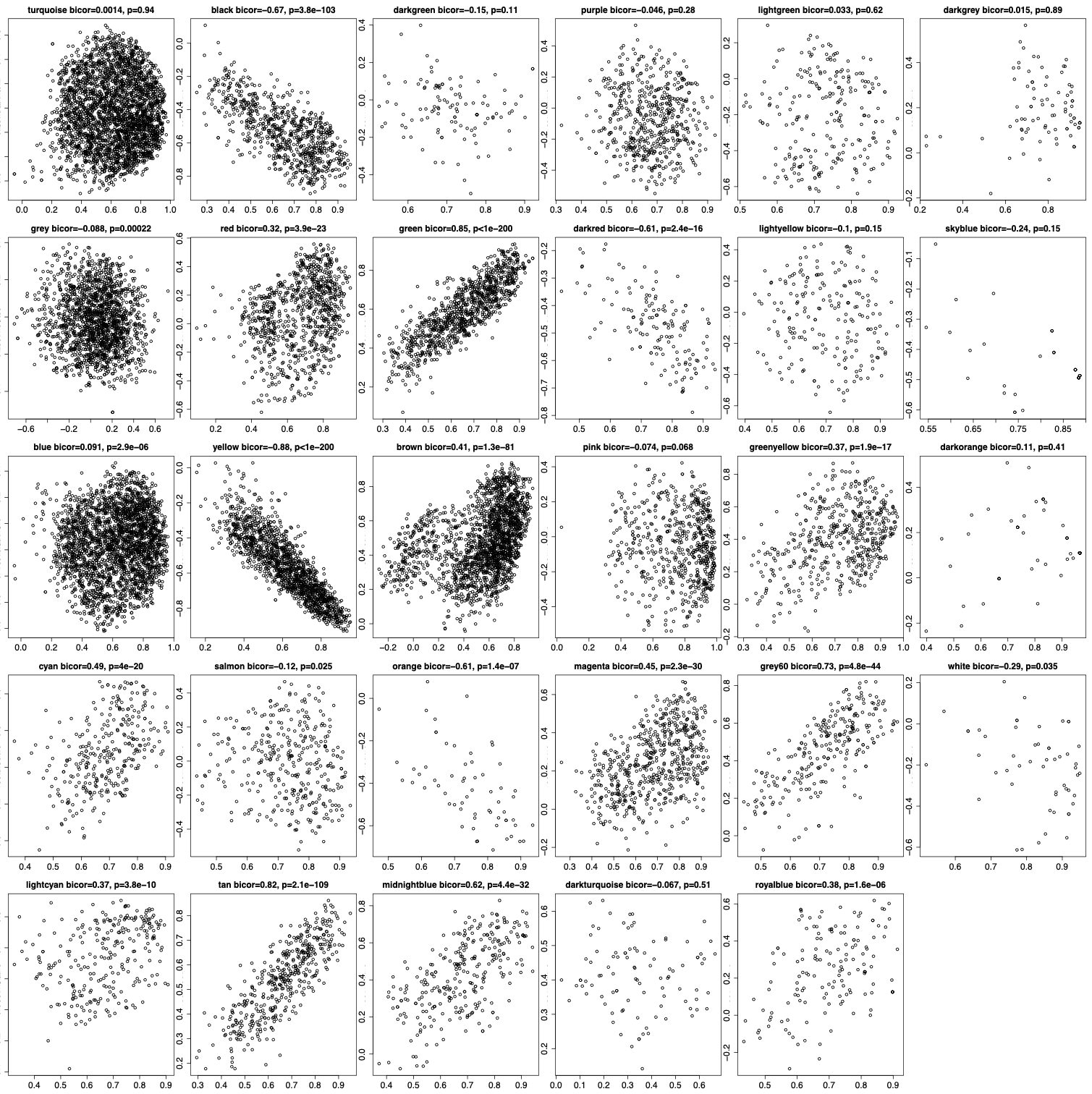

**Supplementary Information S11: Module membership versus gene significance for temperature.** Scatter plots of module membership (x-axis) versus gene significance for temperature (y-axis) for all genes in each of the 29 modules of the *Closterium* WGCNA, including the grey module, which contains genes not assigned to any module. Each circle represents one gene. Panel titles give the module name, the biweight midcorrelation (bicor) between module membership and gene significance, and the corresponding p-value. Bicor was used as a robust measure of correlation in the co-expression analysis; exact p-values are shown unless p < 1e−200. Corresponds to Supplementary Figure S1 (bottom).

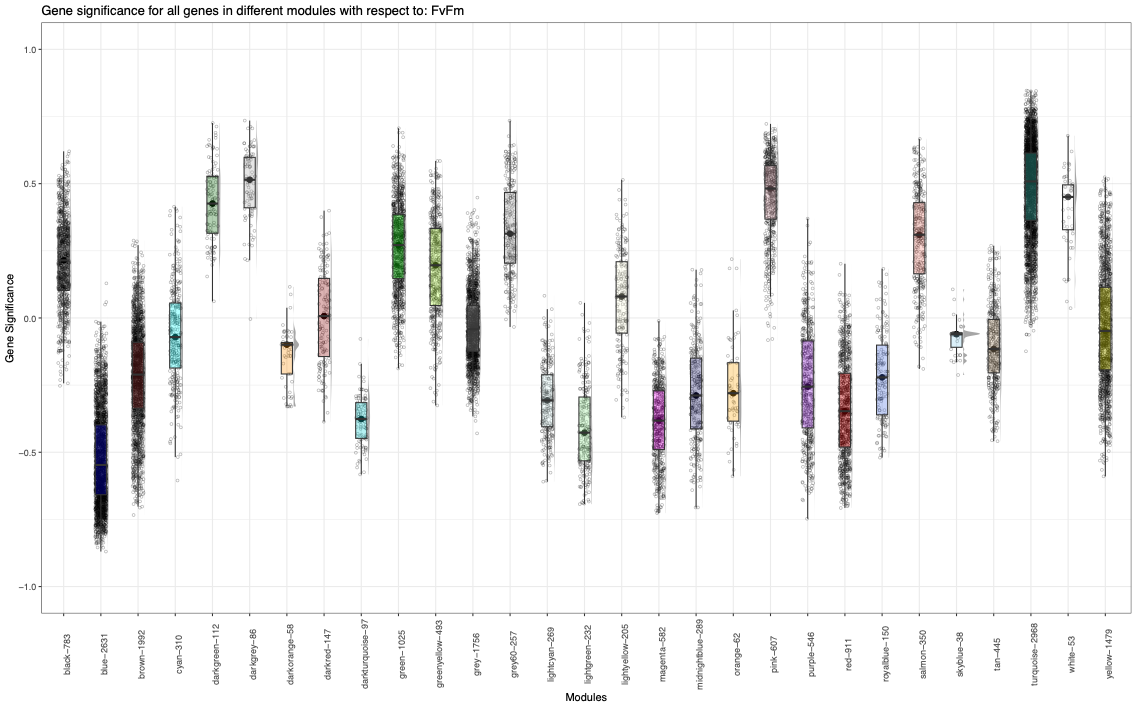

**Supplementary Information S12: Gene significance for F_v_/F_m_ across WGCNA modules.** Box plots of gene significance (correlation of gene expression with F_v_/F_m_; y-axis) for all genes of each module of the *Closterium* WGCNA (x-axis). Numbers after the module names give the number of genes per module; the grey module contains genes not assigned to any module. Boxes show the median and interquartile range, whiskers extend to the most extreme values within 1.5 × the interquartile range, open circles represent individual genes and grey density curves show their distribution.

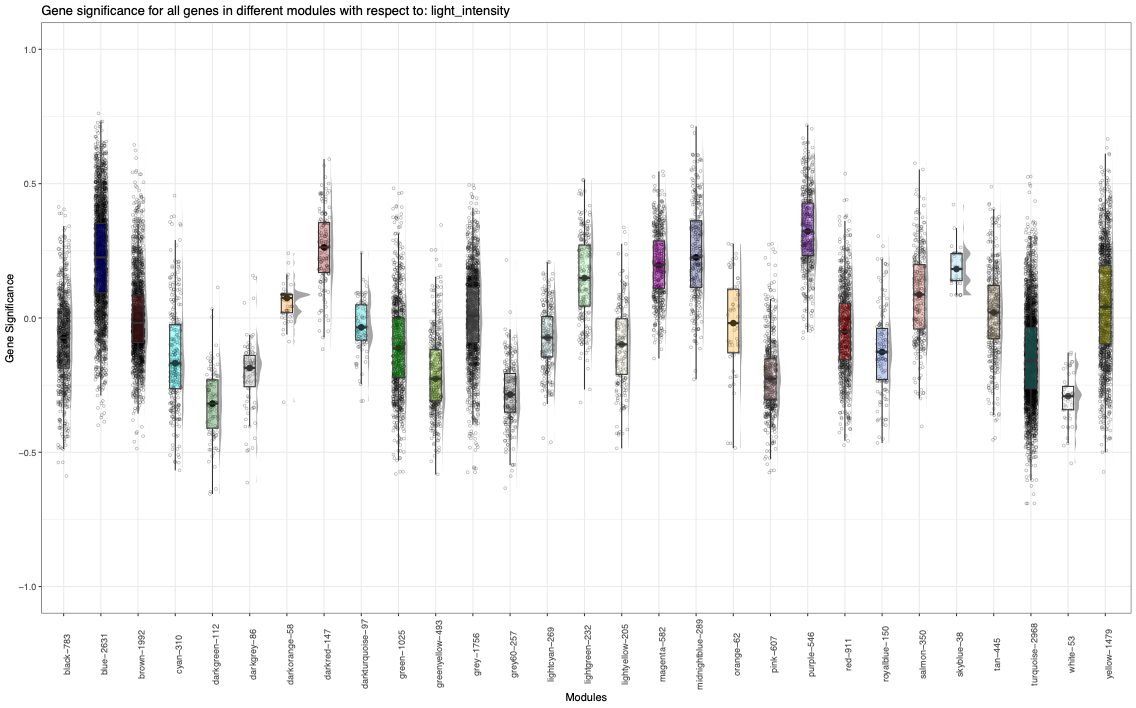

**Supplementary Information S13: Gene significance for light intensity across WGCNA modules.** Box plots of gene significance (correlation of gene expression with light intensity; y-axis) for all genes of each module of the *Closterium* WGCNA (x-axis). Numbers after the module names give the number of genes per module; the grey module contains genes not assigned to any module. Boxes show the median and interquartile range, whiskers extend to the most extreme values within 1.5 × the interquartile range, open circles represent individual genes and grey density curves show their distribution.

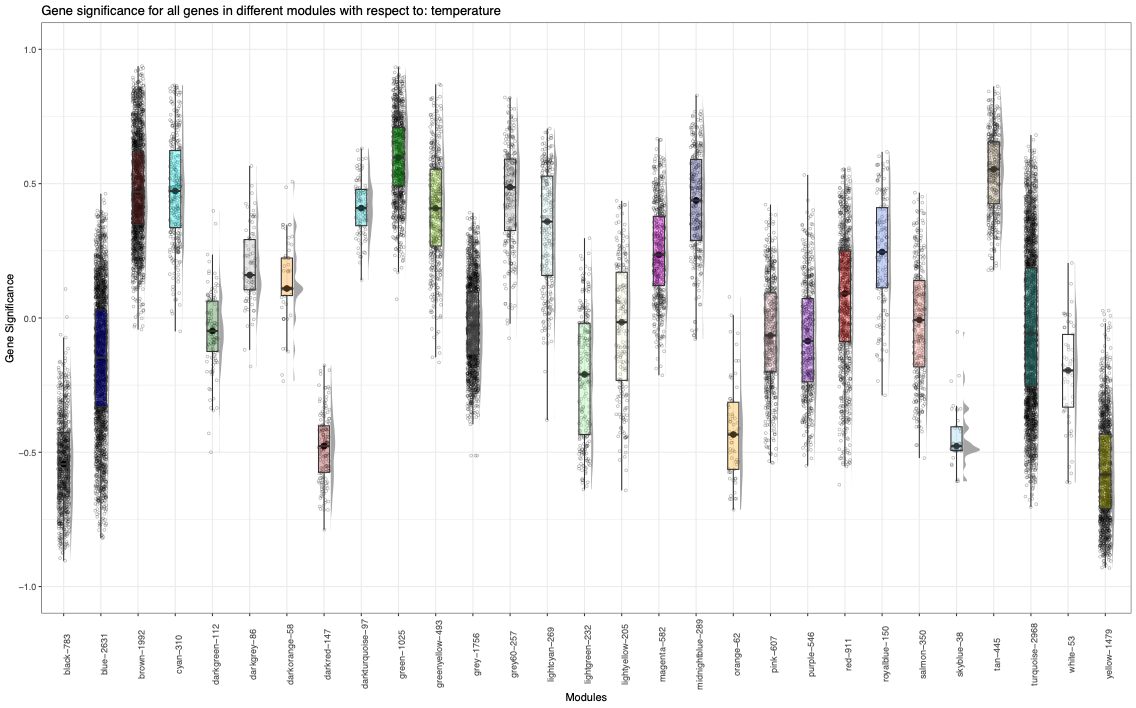

**Supplementary Information S14: Gene significance for temperature across WGCNA modules.** Box plots of gene significance (correlation of gene expression with temperature; y-axis) for all genes of each module of the *Closterium* WGCNA (x-axis). Numbers after the module names give the number of genes per module; the grey module contains genes not assigned to any module. Boxes show the median and interquartile range, whiskers extend to the most extreme values within 1.5 × the interquartile range, open circles represent individual genes and grey density curves show their distribution.

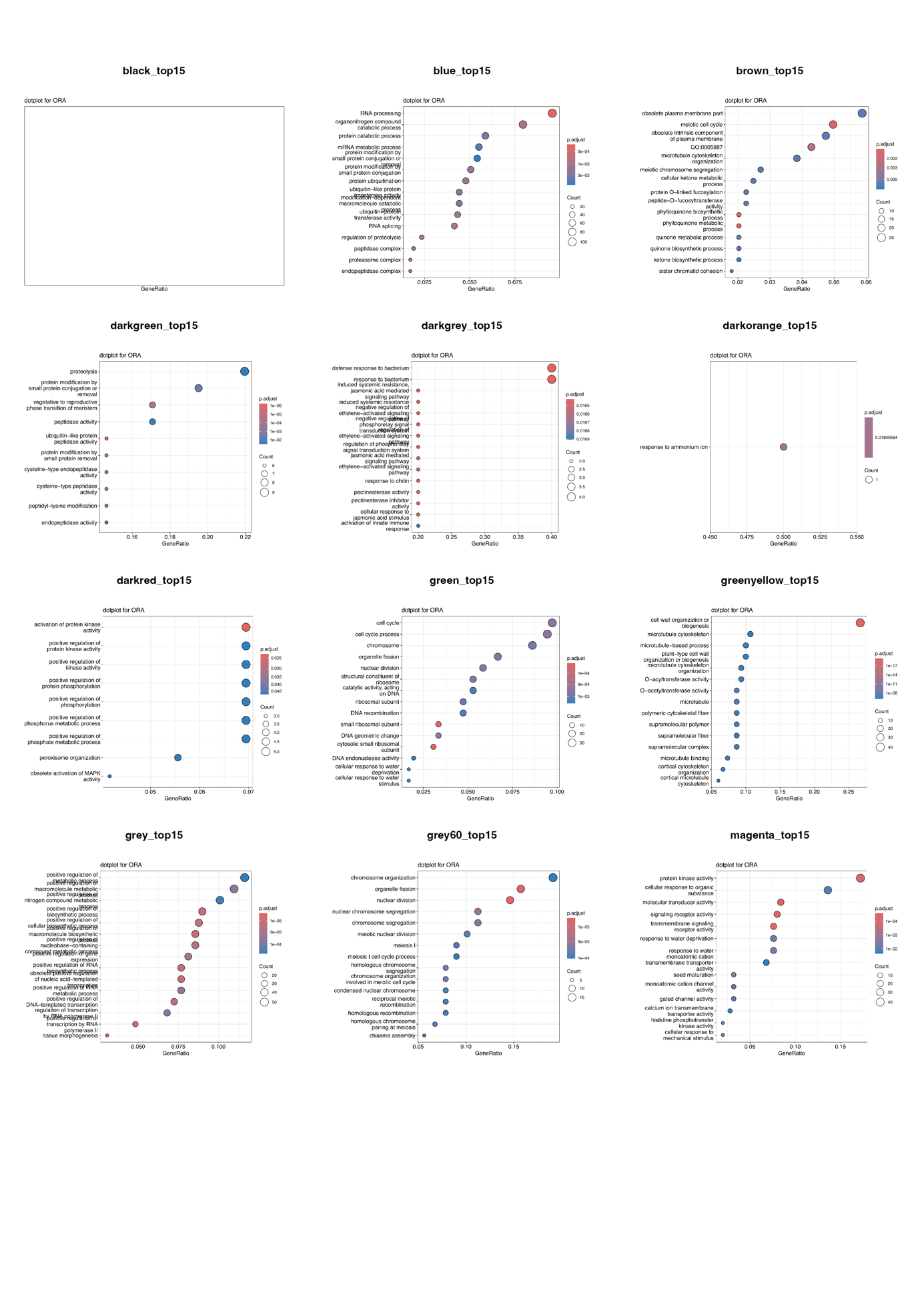

**Supplementary Information S15: GO-term over-representation analysis of *Closterium* WGCNA modules, part 1.** Dot plots of the top 15 over-represented Gene Ontology (GO) terms for each co-expression module of the *Closterium* WGCNA (modules black to magenta, in alphabetical order). Over-representation analysis (ORA) was performed with the enricher function of the clusterProfiler package, using a one-sided hypergeometric test with Benjamini–Hochberg adjustment for multiple testing; only terms with an adjusted p-value < 0.05 are shown. x-axis: gene ratio (fraction of module genes annotated with the term); dot size: number of genes (Count); dot colour: adjusted p-value (p.adjust). Modules without significantly over-represented terms are shown as empty panels (black). Continued in the next figure.

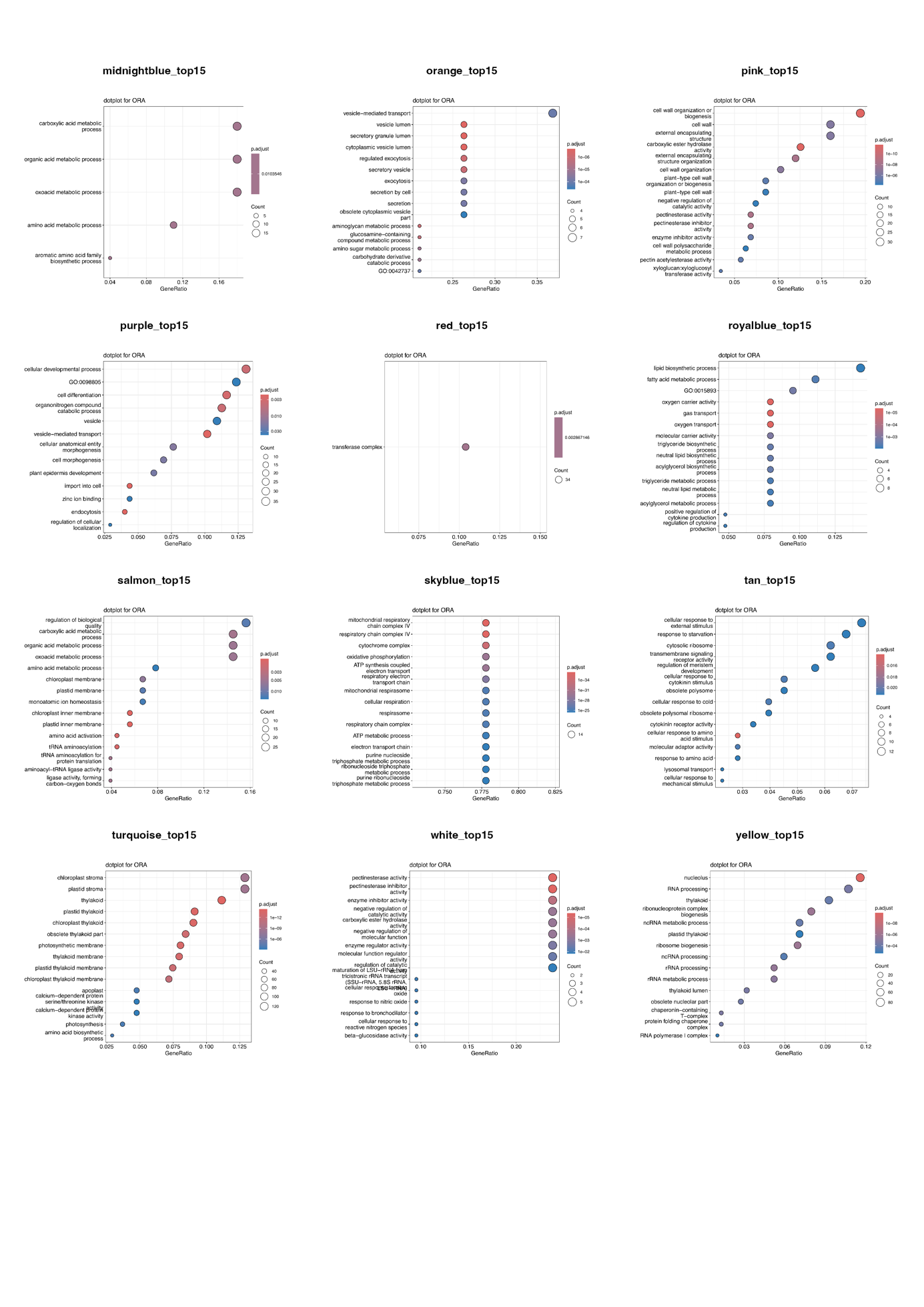

**Supplementary Information S16: GO-term over-representation analysis of *Closterium* WGCNA modules, part 2.** Dot plots of the top 15 over-represented Gene Ontology (GO) terms for each co-expression module of the *Closterium* WGCNA (modules midnightblue to yellow, in alphabetical order). Over-representation analysis (ORA) was performed with the enricher function of the clusterProfiler package, using a one-sided hypergeometric test with Benjamini–Hochberg adjustment for multiple testing; only terms with an adjusted p-value < 0.05 are shown. x-axis: gene ratio (fraction of module genes annotated with the term); dot size: number of genes (Count); dot colour: adjusted p-value (p.adjust). Modules cyan, darkturquoise, lightcyan, lightgreen and lightyellow are not shown.

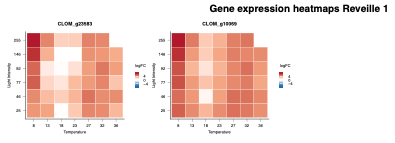

**Supplementary Information S17: Expression of *Closterium* REVEILLE genes across the gradient table.** Heatmaps for the two *Closterium* genes encoding putative REVEILLE (RVE) transcription factors (see Supplementary Information S26). Each panel represents one gene (gene ID above the panel) and shows its log_2_ fold change (logFC) in every gradient-table condition relative to the control condition (20 °C, 20 µmol photons m^−2^ s^−1^). x-axis: temperature (°C); y-axis: light intensity (µmol photons m^−2^ s^−1^). Red indicates up- and blue downregulation; colour scales are scaled per gene (see legend beside each panel). The condition 255 µmol photons m^−2^ s^−1^/36 °C is not shown (see Supplementary Information S6).

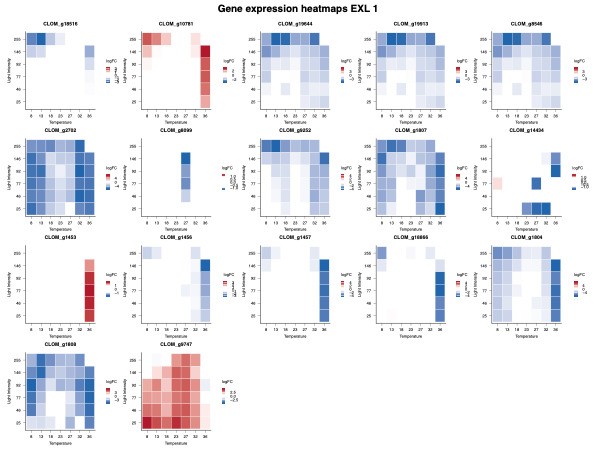

**Supplementary Information S18: Expression of *Closterium* EXORDIUM-LIKE genes across the gradient table.** Heatmaps for the 17 *Closterium* genes encoding putative EXORDIUM-LIKE (EXL) proteins (see Supplementary Information S25). Each panel represents one gene (gene ID above the panel) and shows its log_2_ fold change (logFC) in every gradient-table condition relative to the control condition (20 °C, 20 µmol photons m^−2^ s^−1^). x-axis: temperature (°C); y-axis: light intensity (µmol photons m^−2^ s^−1^). Red indicates up- and blue downregulation; colour scales are scaled per gene (see legend beside each panel). The condition 255 µmol photons m^−2^ s^−1^/36 °C is not shown (see Supplementary Information S6).

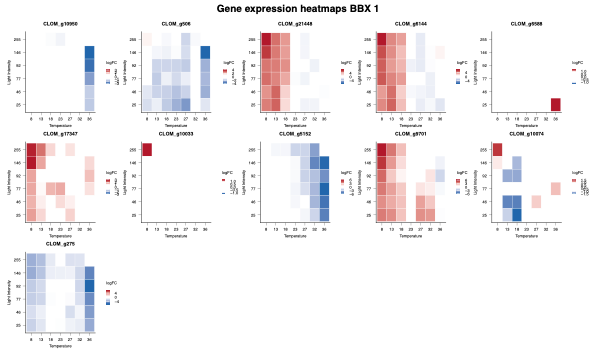

**Supplementary Information S19: Expression of *Closterium* BBX genes across the gradient table.** Heatmaps for the 11 *Closterium* genes encoding putative B-BOX (BBX) zinc-finger proteins. Each panel represents one gene (gene ID above the panel) and shows its log_2_ fold change (logFC) in every gradient-table condition relative to the control condition (20 °C, 20 µmol photons m^−2^ s^−1^). x-axis: temperature (°C); y-axis: light intensity (µmol photons m^−2^ s^−1^). Red indicates up- and blue downregulation; colour scales are scaled per gene (see legend beside each panel). The condition 255 µmol photons m^−2^ s^−1^/36 °C is not shown (see Supplementary Information S6).

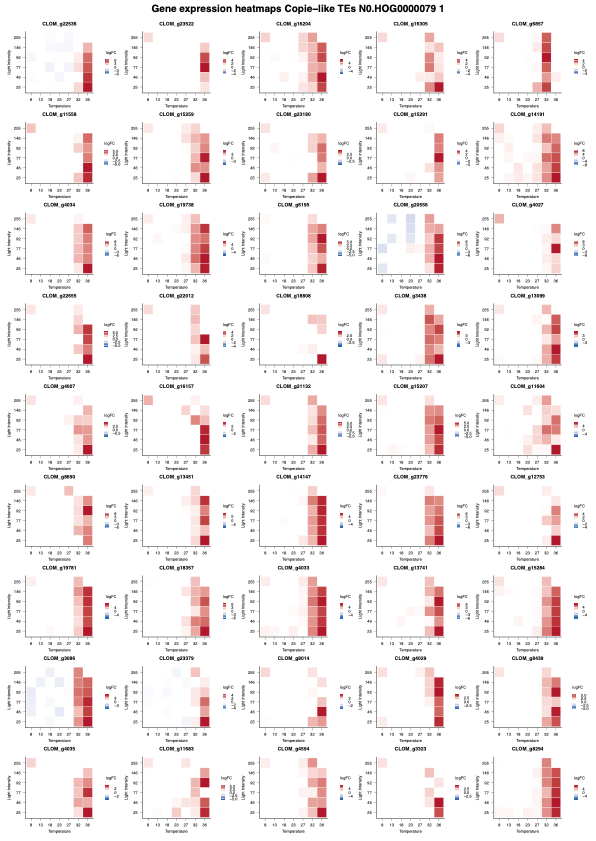

**Supplementary Information S20: Expression of *Closterium* Copia-like transposable elements across the gradient table, part 1.** Heatmaps for genes of the hierarchical orthogroup N0.HOG0000079, which comprises 144 *Closterium* genes encoding Copia-like transposable elements (TEs); part 1 of 4 (45 genes). Each panel represents one gene (gene ID above the panel) and shows its log_2_ fold change (logFC) in every gradient-table condition relative to the control condition (20 °C, 20 µmol photons m^−2^ s^−1^). x-axis: temperature (°C); y-axis: light intensity (µmol photons m^−2^ s^−1^). Red indicates up- and blue downregulation; colour scales are scaled per gene (see legend beside each panel). The condition 255 µmol photons m^−2^ s^−1^/36 °C is not shown (see Supplementary Information S6).

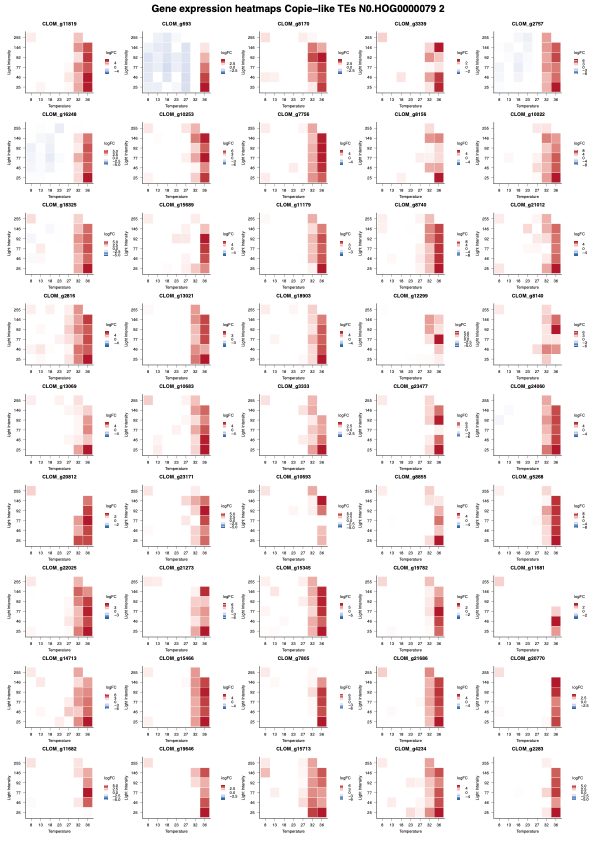

**Supplementary Information S21: Expression of *Closterium* Copia-like transposable elements across the gradient table, part 2.** Continuation of Supplementary Information S20 (45 genes of N0.HOG0000079). Each panel represents one gene (gene ID above the panel) and shows its log_2_ fold change (logFC) in every gradient-table condition relative to the control condition (20 °C, 20 µmol photons m^−2^ s^−1^). x-axis: temperature (°C); y-axis: light intensity (µmol photons m^−2^ s^−1^). Red indicates up- and blue downregulation; colour scales are scaled per gene (see legend beside each panel). The condition 255 µmol photons m^−2^ s^−1^/36 °C is not shown (see Supplementary Information S6).

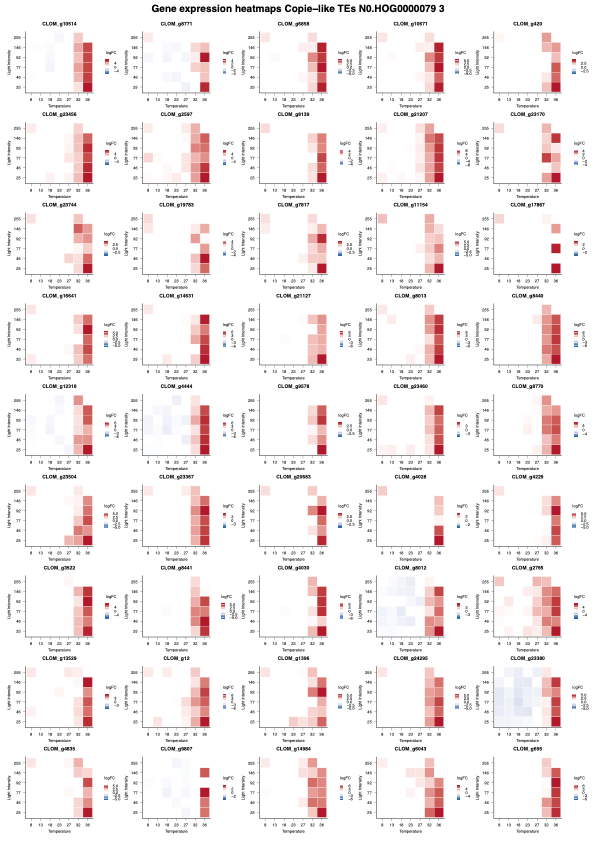

**Supplementary Information S22: Expression of *Closterium* Copia-like transposable elements across the gradient table, part 3.** Continuation of Supplementary Information S20 (45 genes of N0.HOG0000079). Each panel represents one gene (gene ID above the panel) and shows its log_2_ fold change (logFC) in every gradient-table condition relative to the control condition (20 °C, 20 µmol photons m^−2^ s^−1^). x-axis: temperature (°C); y-axis: light intensity (µmol photons m^−2^ s^−1^). Red indicates up- and blue downregulation; colour scales are scaled per gene (see legend beside each panel). The condition 255 µmol photons m^−2^ s^−1^/36 °C is not shown (see Supplementary Information S6).

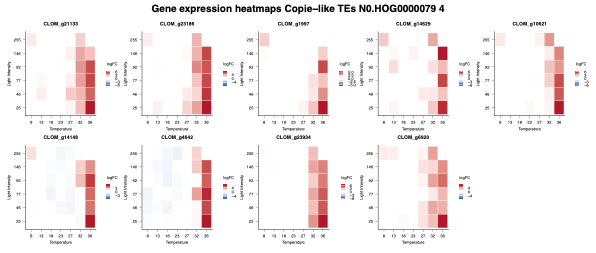

**Supplementary Information S23: Expression of *Closterium* Copia-like transposable elements across the gradient table, part 4.** Continuation of Supplementary Information S20 (nine genes of N0.HOG0000079). Each panel represents one gene (gene ID above the panel) and shows its log_2_ fold change (logFC) in every gradient-table condition relative to the control condition (20 °C, 20 µmol photons m^−2^ s^−1^). x-axis: temperature (°C); y-axis: light intensity (µmol photons m^−2^ s^−1^). Red indicates up- and blue downregulation; colour scales are scaled per gene (see legend beside each panel). The condition 255 µmol photons m^−2^ s^−1^/36 °C is not shown (see Supplementary Information S6).

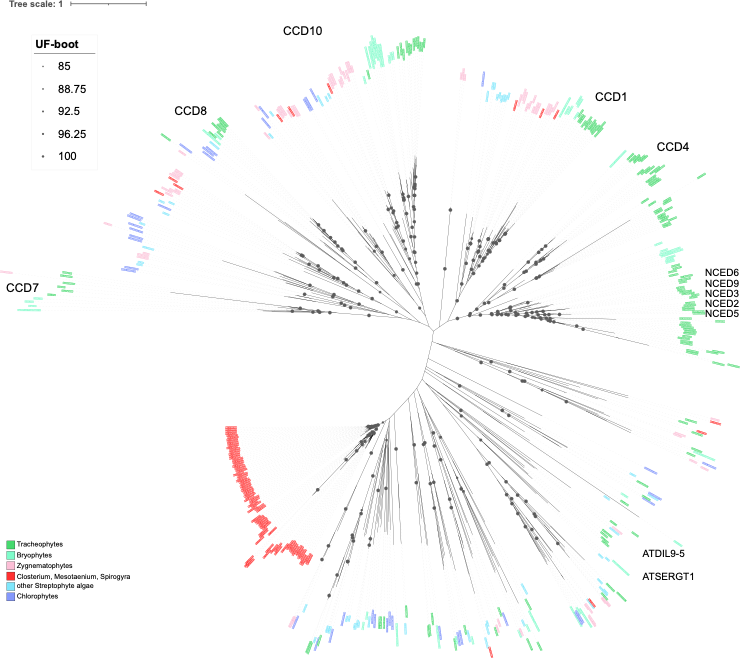

**Supplementary Information S24: Phylogeny of carotenoid cleavage dioxygenases (CCDs) including CCD1.** Maximum likelihood phylogeny of CCD1 homologs and related CCD/NCED proteins computed with IQ-TREE. Labelled clades: CCD1, CCD4, CCD7, CCD8, CCD10 and NCED2/3/5/6/9. Grey dots on branches indicate ultrafast bootstrap support (UF-boot) of ≥ 85, with dot size scaled from 85 to 100. Tips are coloured by lineage: tracheophytes (dark green), bryophytes (light green), zygnematophytes (pink), with *Closterium*, *Mesotaenium* and *Spirogyra* highlighted in red, other streptophyte algae (cyan) and chlorophytes (blue). Labels mark *Arabidopsis thaliana* reference proteins. Scale bar: 1 substitution per site.

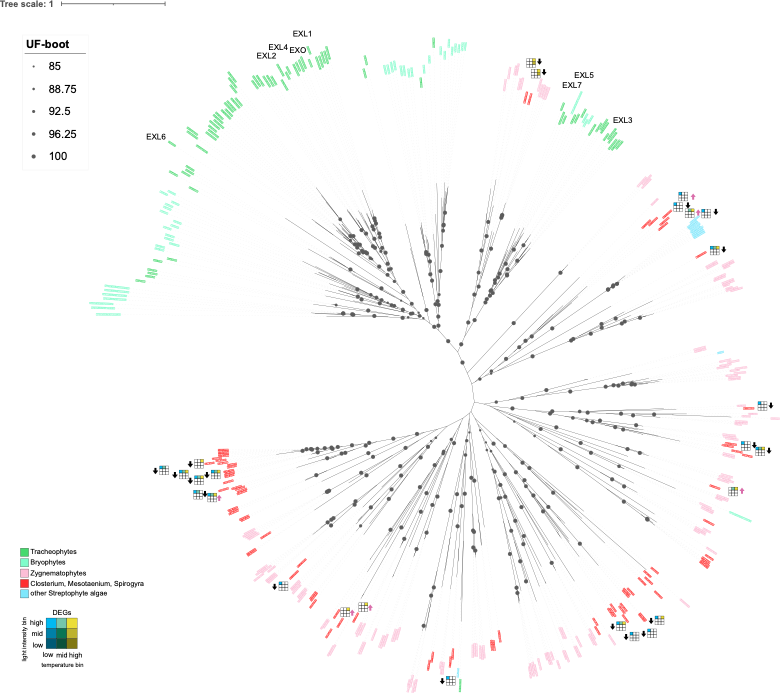

**Supplementary Information S25: Phylogeny of EXORDIUM and EXORDIUM-LIKE (EXL) proteins.** Maximum likelihood phylogeny of EXO/EXL homologs computed with IQ-TREE. Labels mark *A. thaliana* EXO and EXL1–7. Grey dots on branches indicate ultrafast bootstrap support (UF-boot) of ≥ 85, with dot size scaled from 85 to 100. Tips are coloured by lineage: tracheophytes (dark green), bryophytes (light green), zygnematophytes (pink), with *Closterium*, *Mesotaenium* and *Spirogyra* highlighted in red, other streptophyte algae (cyan). Labels mark *Arabidopsis thaliana* reference proteins. Scale bar: 1 substitution per site. Grid symbols next to *Closterium* tips summarise differential expression of the respective gene across the gradient table: the 3 × 3 grid represents low, mid and high light-intensity bins (rows) by low, mid and high temperature bins (columns), filled cells mark bins in which the gene was differentially expressed, and pink upward and black downward arrows indicate up- and downregulation, respectively.

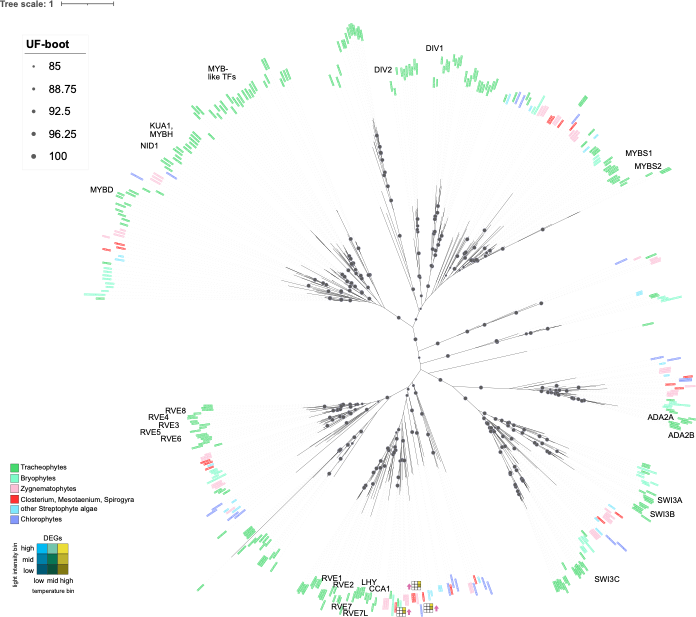

**Supplementary Information S26: Phylogeny of REVEILLE (RVE) and related MYB proteins.** Maximum likelihood phylogeny of RVE homologs and related MYB-domain proteins computed with IQ-TREE. Labelled clades include RVE1–8, RVE7L, LHY and CCA1, as well as DIV1/2, MYBS1/2, KUA1/MYBH, NID1, MYBD, ADA2A/B and SWI3A–C. Grey dots on branches indicate ultrafast bootstrap support (UF-boot) of ≥ 85, with dot size scaled from 85 to 100. Tips are coloured by lineage: tracheophytes (dark green), bryophytes (light green), zygnematophytes (pink), with *Closterium*, *Mesotaenium* and *Spirogyra* highlighted in red, other streptophyte algae (cyan) and chlorophytes (blue). Labels mark *Arabidopsis thaliana* reference proteins. Scale bar: 1 substitution per site. Grid symbols next to *Closterium* tips summarise differential expression of the respective gene across the gradient table: the 3 × 3 grid represents low, mid and high light-intensity bins (rows) by low, mid and high temperature bins (columns), filled cells mark bins in which the gene was differentially expressed, and pink upward and black downward arrows indicate up- and downregulation, respectively.
