## Supplemental Figures S1 to S4 for "Unified bifactorial gradients reveal conserved response programs of divergent zygnematophytes"

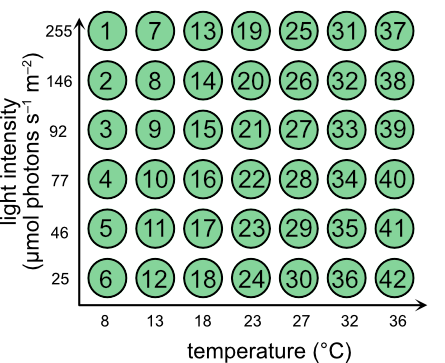

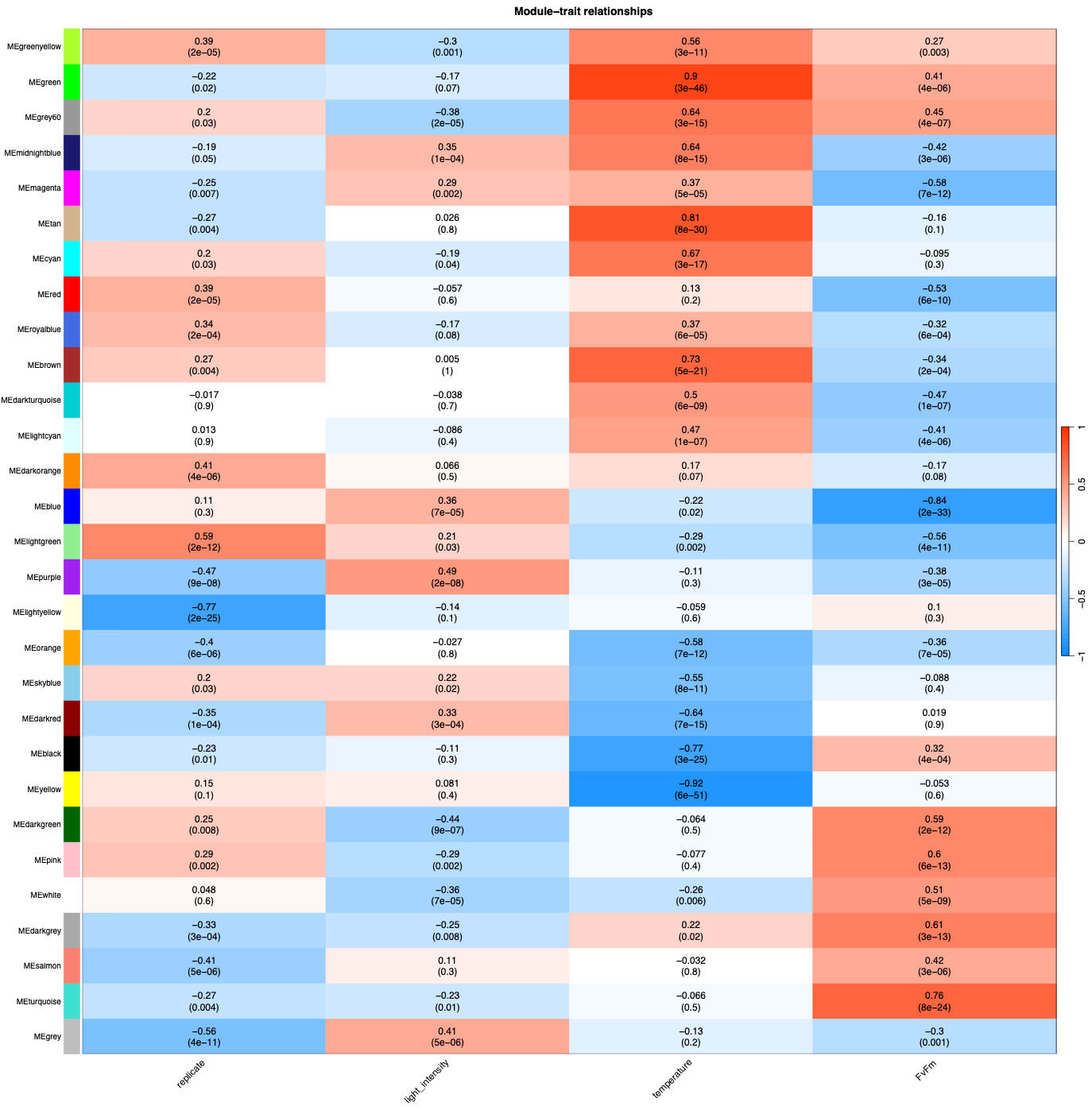

**Supplementary Figure S1: Sample layout of the gradient table and module–trait relationships.** Top: layout of the 42 sample positions on the temperature–light gradient table. Numbers give the sample position, which is also used in the sample names (e.g. CL1_15 = biological replicate 1, position 15); the control (20 °C, 20 µmol photons m^−2^ s^−1^) is sample 43. x-axis: temperature (°C); y-axis: light intensity (µmol photons m^−2^ s^−1^). Bottom: heatmap of the correlation between the module eigengenes (ME, rows) of the *Closterium* weighted gene co-expression network analysis (WGCNA) and the traits replicate, light intensity, temperature and F_v_/F_m_ (columns). Each cell shows the correlation coefficient and, in parentheses, the corresponding Student asymptotic p-value. Colours range from positive (red) to negative (blue) correlation; module colours are shown on the left.

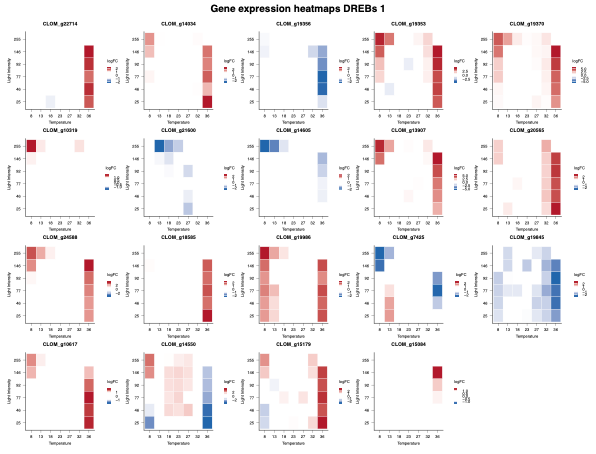

**Supplementary Figure S2: Expression of *Closterium* DREB genes across the gradient table.** Heatmaps for the 19 *Closterium* genes encoding putative DEHYDRATION-RESPONSIVE ELEMENT-BINDING (DREB) transcription factors. Each panel represents one gene (gene ID above the panel) and shows its log_2_ fold change (logFC) in every gradient-table condition relative to the control condition (20 °C, 20 µmol photons m^−2^ s^−1^). x-axis: temperature (°C); y-axis: light intensity (µmol photons m^−2^ s^−1^). Red indicates up- and blue downregulation; colour scales are scaled per gene (see legend beside each panel). The condition 255 µmol photons m^−2^ s^−1^/36 °C is not shown (see Supplementary Figure S7).

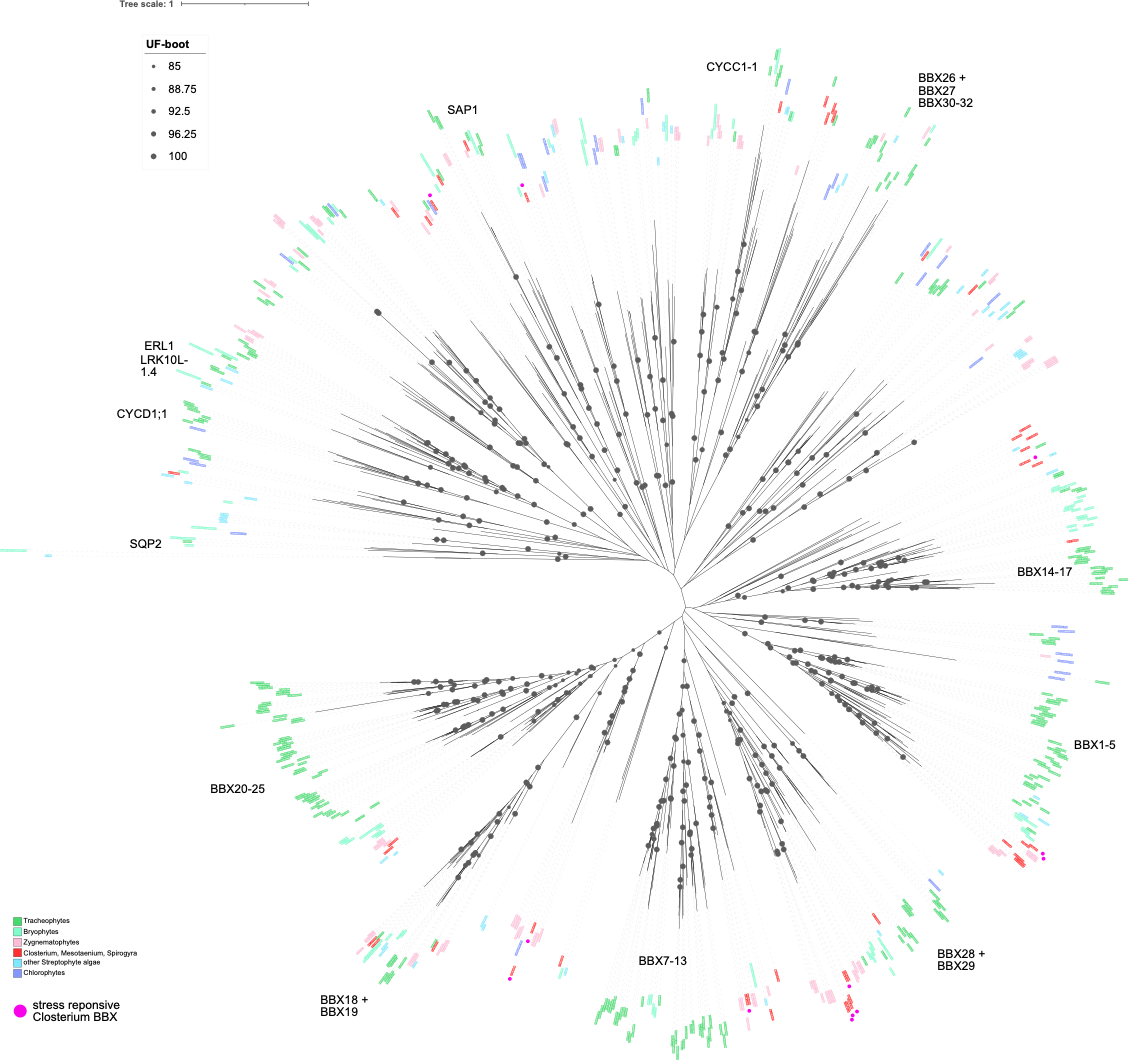

**Supplementary Figure S3: Phylogeny of B-box (BBX) proteins.** Maximum likelihood phylogeny of BBX homologs computed with IQ-TREE. Labelled clades include the *A. thaliana* BBX subgroups (BBX1–5, BBX7–13, BBX14–17, BBX18 + BBX19, BBX20–25, BBX26 + BBX27/BBX30–32, BBX28 + BBX29) as well as further proteins recovered by the homology search. Magenta dots mark stress-responsive *Closterium* BBX genes (see Supplementary Figure S21). Grey dots on branches indicate ultrafast bootstrap support (UF-boot) of ≥ 85, with dot size scaled from 85 to 100. Tips are coloured by lineage: tracheophytes (dark green), bryophytes (light green), zygnematophytes (pink), with *Closterium*, *Mesotaenium* and *Spirogyra* highlighted in red, other streptophyte algae (cyan) and chlorophytes (blue). Labels mark *Arabidopsis thaliana* reference proteins. Scale bar: 1 substitution per site.

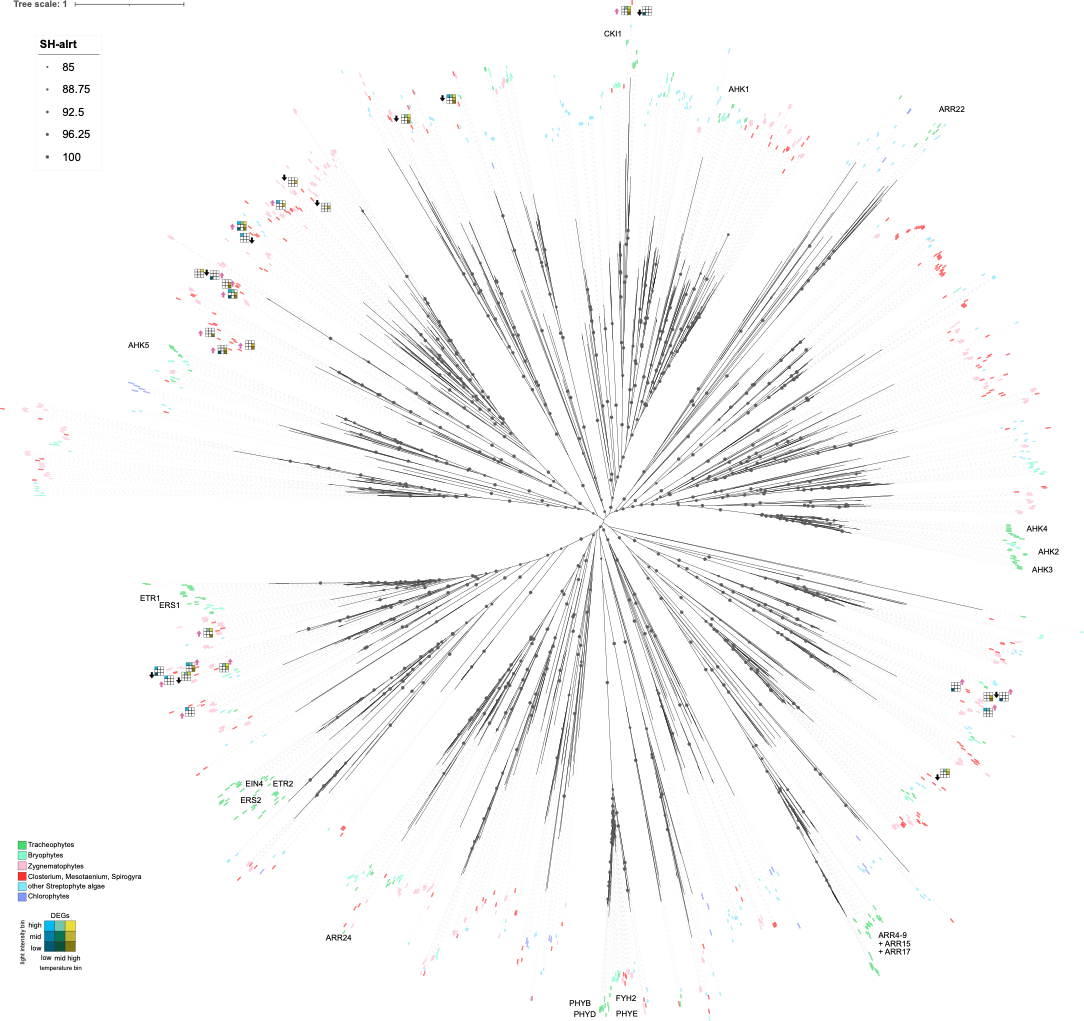

**Supplementary Figure S4: Phylogeny of ETR1 homologs and related histidine kinases.** Maximum likelihood phylogeny of ETHYLENE RESPONSE 1 (ETR1) homologs and related two-component signalling proteins computed with IQ-TREE. Labelled clades include the ethylene receptors (ETR1, ERS1, ETR2, ERS2, EIN4), cytokinin and other histidine kinases (AHK1–5, CKI1), response regulators (ARR4–9, ARR15, ARR17, ARR22, ARR24) and phytochromes (PHYB, PHYD, PHYE). Grey dots on branches indicate SH-aLRT support of ≥ 85, with dot size scaled from 85 to 100. Tips are coloured by lineage: tracheophytes (dark green), bryophytes (light green), zygnematophytes (pink), with *Closterium*, *Mesotaenium* and *Spirogyra* highlighted in red, other streptophyte algae (cyan) and chlorophytes (blue). Labels mark *Arabidopsis thaliana* reference proteins. Scale bar: 1 substitution per site. Grid symbols next to *Closterium* tips summarise differential expression of the respective gene across the gradient table: the 3 × 3 grid represents low, mid and high light-intensity bins (rows) by low, mid and high temperature bins (columns), filled cells mark bins in which the gene was differentially expressed, and pink upward and black downward arrows indicate up- and downregulation, respectively.
